# Tumor endothelial cells promote metastasis as functional components of heterotypic tumor clusters

**DOI:** 10.64898/2026.12.04.771535

**Authors:** Nako Maishi, Hiroshi Kikuchi, Masatoshi Maeki, Takeshi Munekata, Takamasa Nishikawa, Jun Furumido, Mineyoshi Sato, Zi Jia, Li Yu, Yui Umeyama, Ikuko Takahashi, Ryo Takeda, Manabu Tokeshi, Ryuji Matsumoto, Takahiro Osawa, Shinya Tanaka, Takashige Abe, Yasuhiro Hida, Kyoko Hida

## Abstract

Circulating tumor cell (CTC) clusters play an important role in hematogenous metastasis, and interactions with nonmalignant cells can enhance their metastatic potential. However, the presence and functional significance of endothelial cells (ECs) within heterotypic tumor clusters remain unclear. Here, we investigated the clinical relevance and metastatic function of heterotypic tumor–EC clusters in renal cell carcinoma (RCC). Histopathological analysis identified intravascular tumor cell clusters surrounded by ECs in primary RCC specimens, and their presence was associated with shorter progression-free survival in patients without distant metastasis. Using a marker-independent microfluidic device, multicellular clusters containing tumor cells and EC-associated components were detected in the peripheral blood of patients with RCC. To investigate the functional contribution of tumor endothelial cells (TECs), we established an experimental model of heterotypic tumor clusters that recapitulated the endothelial organization observed in clinical specimens. Clusters containing TECs exhibited enhanced pulmonary metastasis compared with tumor-only or normal EC-containing clusters despite comparable initial lung accumulation. This metastatic advantage was accompanied with increased transendothelial migration, survival under nutrient-restricted conditions, and tumorigenic potential. Mechanistically, TEC-derived TGFβ2 induced the expression of MMP2 in tumor cells, and the knockdown of either TEC-derived TGFβ2 or tumor cell MMP2 suppressed transendothelial migration. Similar metastasis-promoting effects of TECs were observed in a melanoma model. Collectively, these findings indicate the previously underappreciated role of TECs as functional components of heterotypic tumor clusters that promote hematogenous metastasis, thereby highlighting the potential clinical significance of tumor–EC clusters.

**Significance:** Tumor endothelial cells function as active components of heterotypic tumor clusters that promote hematogenous metastasis, which indicates the potential clinical value of these clusters as markers of disease progression.

## Introduction

Tumor metastasis is a major cause of poor patient outcomes, and it remains a principal obstacle to successful cancer treatment (1,2). Metastatic progression is governed not only by tumor cell-–intrinsic properties but also by dynamic interactions with nonmalignant cells encountered throughout the metastatic cascade (3,4). During hematogenous metastasis, tumor cells undergo a series of steps that include intravasation at the primary site, survival in the circulation, arrest within the vasculature of distant organs, extravasation, and subsequent survival and growth at the metastatic sites (3,5). At multiple steps in this process, tumor cells interact with blood vessels and vascular endothelial cells (ECs).

Tumor blood vessels support tumor growth by supplying oxygen and nutrients and provide routes for hematogenous dissemination (6,7). Endothelial cells within tumor vasculature, commonly referred to as tumor endothelial cells (TECs), acquire molecular and cellular properties that are distinct from those of normal endothelial cells (NECs). In our previous study, TECs have been shown to exhibit multiple aberrant phenotypes, including enhanced proliferation and migration (8), chromosomal abnormalities (9,10), and increased expression of drug efflux transporters (11,12). In addition, TEC phenotypes have been shown to vary in accordance with the properties of the tumors from which they originate. For example, TECs isolated from highly metastatic tumors exhibit more pronounced proangiogenic and stem-like phenotypes than those derived from low-metastatic tumors (13). Moreover, TECs produce angiocrine factors that actively regulate malignant tumor cell behavior. Biglycan was previously identified as a TEC-enriched angiocrine factor (14), and its upregulation in TECs derived from highly metastatic tumors has been shown to promote tumor cell intravasation and distant metastasis (15). Collectively, TECs can acquire heterogeneous tumor-associated phenotypes and actively regulate tumor cell behavior and metastatic progression.

Once tumor cells enter the bloodstream, they can circulate as circulating tumor cells (CTCs), either individually or as multicellular CTC clusters. Although less abundant than single CTCs, CTC clusters possess markedly greater metastatic potential, and their presence has been associated with adverse clinical outcomes (16). In addition, CTC clusters consist of tumor cells (homotypic clusters) or nonmalignant cellular components, including platelets, immune cells, and cancer-associated fibroblasts (heterotypic clusters) (17). Functional studies have indicated that nonmalignant cellular partners can influence CTC behavior. For example, neutrophils associated with CTCs can promote tumor cell cycle progression and metastatic seeding (18). Therefore, the biological properties of heterotypic CTC clusters are influenced not only by tumor cells but also by the identity and functional properties of their nonmalignant cellular partners.

Several observations support the possibility that ECs can accompany tumor cells during hematogenous dissemination. Sugino et al. identified EC-covered tumor emboli in human cancers, particularly renal cell carcinoma (RCC), hepatocellular carcinoma, and follicular thyroid carcinoma, and proposed an invasion-independent pathway of hematogenous metastasis involving the release of endothelial cell–covered tumor nests into the circulation (19). Subsequent experimental studies further supported the association of such endothelial cell–covered tumor emboli with metastatic dissemination (20). In RCC, multicellular tumor tissue fragments surrounded by vessel wall elements have also been detected in renal venous blood, and their presence was associated with pulmonary metastasis (21). Furthermore, the experimental association of tumor cells with activated ECs has been shown to protect tumor cells from anoikis and enhance lung metastasis (22). Collectively, these observations support the concept that ECs may contribute to hematogenous dissemination not only as components of the vascular wall but also through their physical and functional association with disseminating tumor cells.

Despite these observations, whether the tumor-associated phenotypes of TECs influence the behavior and metastatic potential of EC-associated tumor clusters remains unclear. Given that TECs acquire distinct molecular and functional properties compared with NECs and exhibit phenotypic heterogeneity depending on the tumor microenvironment, ECs associated with tumor cell clusters may not simply represent passive cellular components. Instead, TEC-specific properties may influence tumor cell behavior within heterotypic clusters, thereby contributing to metastatic progression. We therefore hypothesized that TECs act as functional components of heterotypic tumor clusters and promote metastasis through their interactions with tumor cells.

In this study, the presence and clinical significance of EC-associated tumor clusters in human RCC tissues and peripheral blood were initially examined. Then, heterotypic tumor endothelial clusters were reconstructed using RCC cells together with TECs or NECs to investigate the mechanism by which association with TECs affects tumor cell behavior and metastatic potential. In addition, the transcriptional and functional changes induced in tumor cells within TEC-containing clusters were further characterized, and the TEC-derived angiocrine mechanism that contributes to these effects was investigated. Finally, using an independent hematogenous metastasis model, whether the functional contribution of TECs to heterotypic tumor clusters extends beyond RCC was examined. Together, our findings identify TECs as functional components of heterotypic tumor clusters that can enhance metastatic competence.

## Results

### Tumor–EC clusters are associated with poor clinical outcomes and are detected in the circulation of patients with RCC

We first examined the tumor cell clusters within the vasculature of surgically resected RCC specimens. Histopathological analysis revealed intravascular tumor cell clusters surrounded by CD31-positive ECs, hereafter referred to as Tumor–EC clusters (Fig. 1A). To investigate the clinical significance of these Tumor–EC clusters, tumor specimens from 256 patients with T1–T2 RCC without preoperative metastasis were retrospectively analyzed (Table 1). Tumor–EC cluster-positive cases were defined by the presence of intravascular clusters comprising three or more tumor cells surrounded by CD31-positive ECs (Fig. 1A). Double immunostaining for the RCC marker CA9 and the endothelial marker CD31 further confirmed that these structures consisted of tumor cells surrounded by ECs (Fig. 1B). Patients with Tumor–EC clusters showed significantly shorter progression-free survival (PFS) than those without such clusters (Fig. 1C), indicating an association between the presence of Tumor–EC clusters in primary RCC and poor clinical outcome.

**Figure 1.**
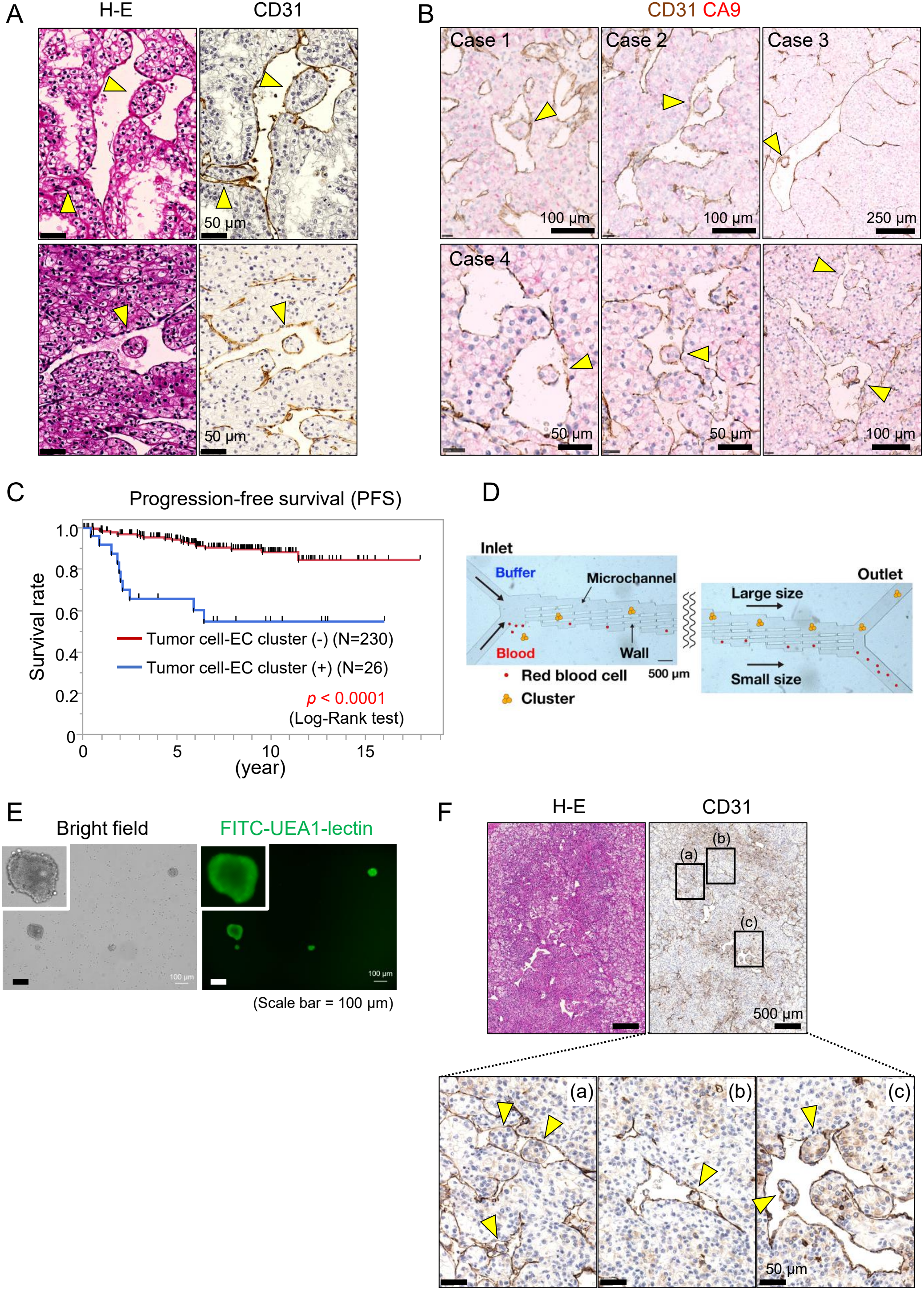
Tumor–EC clusters are associated with poor clinical outcomes and are detected in the circulation of patients with RCC. (A) Representative histological and immunohistochemical images of intravascular tumor cell clusters surrounded by CD31-positive endothelial cells in primary renal cell carcinoma (RCC) specimens. Tumor–EC cluster-positive cases were defined by the presence of intravascular clusters comprising three or more tumor cells surrounded by CD31-positive ECs. Scale bars, 50 μm. (B) Representative double immunostaining for CA9 (red) and CD31 (brown) confirming tumor cells and surrounding ECs within Tumor–EC clusters (arrowheads). The scale bars are indicated in each figure. (C) Kaplan–Meier analysis of progression-free survival (PFS) in patients with T1–T2 RCC in accordance with the presence or absence of Tumor–EC clusters (*n* = 26 positive and 230 negative). Statistical significance was assessed using the log-rank test. (D) Schematic representation of the deterministic lateral displacement (DLD) microfluidic device used to enrich multicellular clusters from the peripheral blood of patients with RCC. The device was designed with a critical separation diameter of 45 μm. (E) Representative images of multicellular tumor cell clusters isolated from the peripheral blood of patients with RCC using the DLD device. UEA1-lectin-positive cells were observed at the periphery of tumor cell clusters. Scale bars, 100 μm. (F) Representative images of intravascular tumor cell clusters surrounded by CD31-positive ECs (arrowheads) in the corresponding primary RCC specimens from patients in whom circulating clusters were detected. The scale bars are indicated in each figure.

**Table 1.** Clinicopathological characteristics of patients with RCC.

| Variables | All (n=256) | Cluster(-) (n=230) | Cluster(+) (n=26) | *P*-value |
|---|---|---|---|---|
| Age, median (IQR) | 63 (53-73) | 63 (53-72) | 71 (57-78) | 0.06 |
| Sex, n (%) |  |  |  | 0.79 |
| Male | 183 (71.5) | 165 (71.7) | 18 (69.2) |  |
| Female | 73 (28.5) | 65 (28.3) | 8 (30.8) |  |
| Type of nephrectomy |  |  |  | 0.46 |
| Radical | 82 (32.0) | 72 (31.3) | 10 (38.5) |  |
| Partial | 174 (68.0) | 158 (68.57) | 16 (61.5) |  |
| pT stage, n (%) |  |  |  | 0.13 |
| pT1a | 190 (74.2) | 175 (76.1) | 15 (57.7) |  |
| pT1b | 54 (21.1) | 44 (19.1) | 10 (38.5) |  |
| pT2a | 8 (3.1) | 7 (3.0) | 1 (3.9) |  |
| pT2b | 4 (1.6) | 4 (1.7) | 0 (0.0) |  |
| Histology, n (%) |  |  |  | 1.00 |
| Clear cell renal cell carcinoma | 254 (99.2) | 227 (99.1) | 26 (100) |  |
| Clear cell papillary renal cell carcinoma | 2 (0.8) | 2 (0.9) | 0 (0.0) |  |
| Grade†, n (%) |  |  |  | 0.01 |
| G1 | 20 (7.8) | 18 (7.8) | 2 (7.7) |  |
| G2 | 186 (72.7) | 173 (75.2) | 13 (50.0) |  |
| G3 | 43 (16.8) | 34 (14.8) | 9 (34.6) |  |
| Unknown | 7 (2.7) | 5 (2.2) | 2 (7.7) |  |
| Lymphovascular invasion |  |  |  | 0.10 |
| Present | 21 (8.2) | 16 (7.0) | 5 (19.2) |  |
| Absent | 227 (88.7) | 207 (90.0) | 20 (76.9) |  |
| Unknown | 8 (3.1) | 7 (3.0) | 1 (3.9) |  |
| Median observation period from surgery (months), median (IQR) | 95 (60-120) | 95 (60-120) | 94 (41-131) | 0.99 |

Data are presented as n (%) unless otherwise indicated.
Tumor–EC cluster-positive cases were defined by the presence of intravascular clusters comprising three or more tumor cells surrounded by CD31-positive endothelial cells.
† Histological grade in accordance with the Japanese pathological criteria.
IQR, interquartile range

We next investigated whether similar tumor cell clusters could also be detected in the circulation of patients with RCC. To enrich rare multicellular clusters in peripheral blood, we used a deterministic lateral displacement (DLD) microfluidic device that separates cellular components in accordance with size, with a critical diameter of 45 μm (Fig. 1D). Using our developed device, CTC clusters were isolated from the blood of patients with RCC. Notably, many of these clusters were surrounded by UEA1 lectin-positive cells (Fig. 1E). Immunofluorescence analysis further revealed that CD31-positive cells were associated with AE1/AE3-positive tumor cell clusters (Supplementary Fig. 1A). The histological examination of the corresponding primary tumors from patients in whom these circulating Tumor–EC clusters were detected also revealed intravascular tumor cell clusters surrounded by CD31-positive ECs (Fig. 1F). Collectively, these findings indicate the presence of Tumor–EC clusters in primary RCC tissues and support the presence of related EC-associated tumor clusters in the circulation. Notably, the presence of Tumor–EC clusters in primary tumors was associated with poor clinical outcome.

### Generation and characterization of Tumor–TEC clusters in vitro

To investigate the biological significance of Tumor–EC clusters in RCC metastasis, an in vitro model of heterotypic Tumor–EC clusters was established. Based on our observation of tumor cell clusters surrounded by ECs within the vasculature of human RCC tissues (Fig. 1), OS-RC-2 RCC cells were co-cultured with TECs isolated from OS-RC-2 xenograft tumors (OS-RC-2 ECs) under nonadherent conditions using nonadherent round-bottom plates (Tumor–TEC clusters). Tumor–NEC clusters generated using normal skin-derived ECs (skin-ECs), as well as OS-RC-2-tumor-only clusters, served as controls (Fig. 2A).

**Figure 2.**
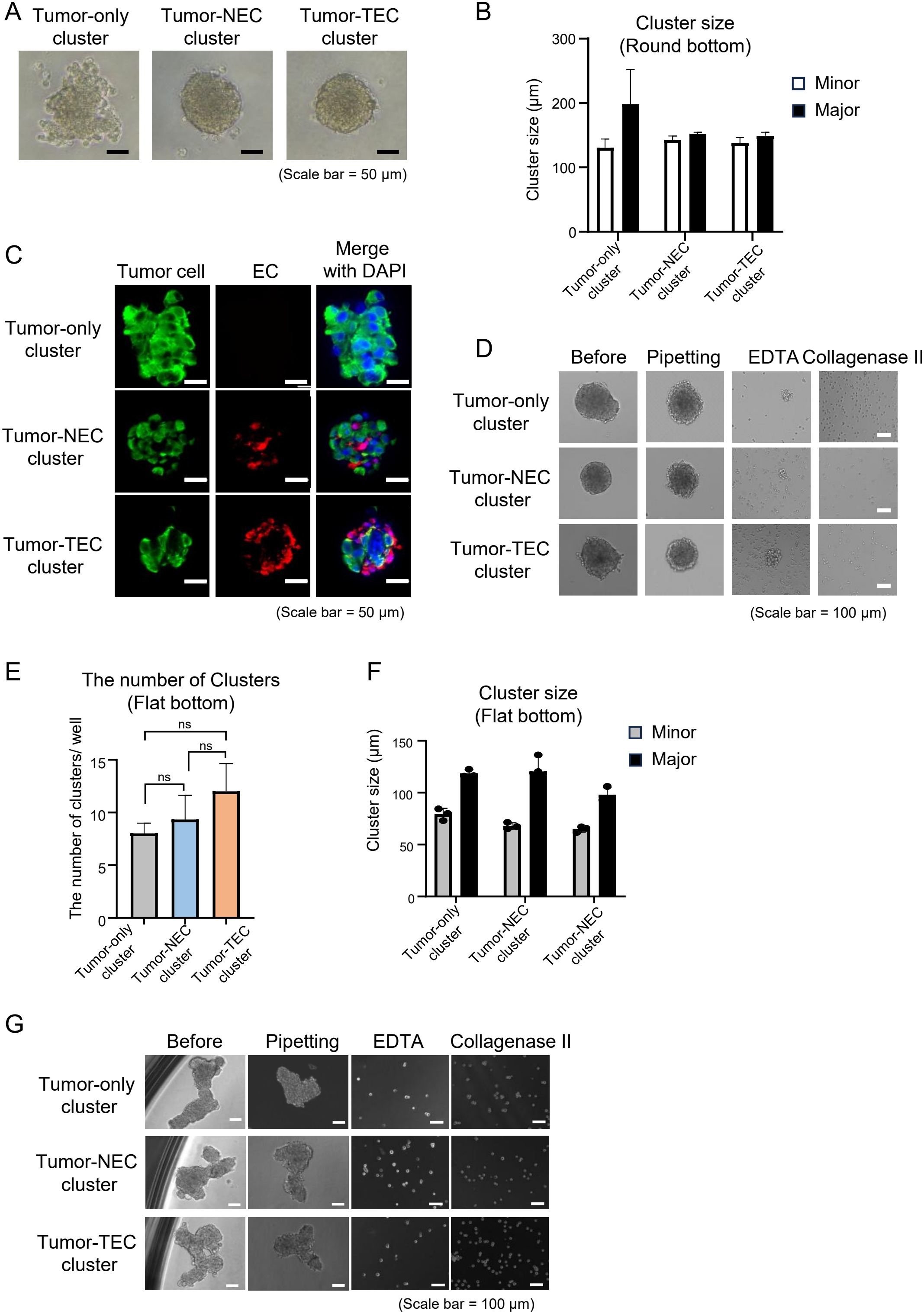
Generation and characterization of Tumor–TEC clusters in vitro. (A) RCC cells were cultured alone or co-cultured with NECs or tumor endothelial cells (TECs) under low-attachment conditions in round-bottom 96-well plates for 24 h. Representative phase-contrast images are shown. Scale bar, 100 μm. (B) Quantification of cluster size. Data are presented as mean ± SD (*n* = 3 independent wells). Statistical analysis was performed using two-way repeated-measure ANOVA. Cluster type showed no significant effect (*P* = 0.2750). (C) Representative immunofluorescence images of clusters in round-bottom plates showing the spatial distribution of tumor cells and ECs within Tumor-only, Tumor–NEC, and Tumor–TEC clusters. TECs were preferentially localized to the cluster periphery, whereas NECs were intermixed with tumor cells. Scale bars, 50 μm. (D) Representative images of cluster stability and morphology in round-bottom plates following mechanical disruption by repeated pipetting (100 cycles), EDTA, or collagenase II. Scale bars, 100 μm. (E) Quantification of the number of clusters. Data are presented as mean ± SD (*n* = 3). Statistical analysis was performed using one-way ANOVA followed by Tukey’s multiple-comparison test. ns, not significant. (F) Cluster size was assessed by measuring the minor and major axes of clusters formed under flat-bottom low-attachment culture conditions. Data are presented as mean ± SD (*n* = 3). Statistical analysis was performed using two-way repeated-measure ANOVA followed by Tukey’s multiple-comparison test. No significant differences were detected among cluster groups for either the minor or major axis in multiple-comparison analysis. (G) Stability of flat-bottom-derived clusters following mechanical disruption by repeated pipetting (100 cycles), EDTA, or collagenase II. Scale bars, 100 μm.

Endothelial cell–containing tumor clusters showed smoother surfaces and a more spherical morphology than tumor-only clusters, with no significant differences in cluster size (Figs. 2A, B). Immunocytochemical analysis further revealed the differences in EC localization within the clusters. TECs were preferentially localized to the cluster periphery, surrounding the tumor cells, whereas NECs were intermingled with tumor cells (Fig. 2C). This peripheral organization of TECs resembled the EC-surrounded tumor clusters observed in human RCC tissues (Fig. 1). The stability of the generated clusters against mechanical disruption was also examined. Tumor-only, Tumor–NEC, and Tumor–TEC clusters largely retained their clustered structure after 100 rounds of pipetting (Fig. 2D), whereas exposure to EDTA or collagenase II resulted in cluster dissociation, which indicates the contribution of cell adhesion and extracellular matrix components to cluster integrity (Fig. 2D).

The Tumor–EC clusters observed in human RCC tissues were not uniformly spherical, and they sometimes exhibited irregular morphologies (Fig. 1). Therefore, clusters were also generated in nonadherent flat-bottom plates, which produced multiple clusters with heterogeneous shapes (Figs. 2E–G). These clusters showed the same mechanical stability and sensitivity to EDTA and collagenase II as those generated in round-bottom plates (Fig. 2G). These tumor clusters were used in subsequent functional experiments.

### Tumor–TEC clusters promote lung metastasis and tumorigenic potential

We next investigated whether association with TECs enhances the metastatic potential of tumor cell clusters using an experimental lung metastasis model. Tumor-only, Tumor–NEC, or Tumor–TEC clusters were injected into mice via the tail vein, and tumor cell localization and metastatic growth in the lungs were monitored by bioluminescence imaging (Fig. 3A). One day after injection, lung bioluminescence signals were comparable among the three groups (Fig. 3B), indicating that association with TECs did not increase the initial accumulation of tumor cells in the lungs. At this time point, histological analysis detected tumor cells and ECs in the lungs following the injection of Tumor–EC clusters (Fig. 3C). At day 24, lung metastatic burden differed significantly among the three groups, with a significantly higher bioluminescent signal in the Tumor–TEC group than in the Tumor–NEC group (Fig. 3D). Thus, association with TECs enhanced the ability of tumor cell clusters to form experimental lung metastasis without increasing their initial accumulation in the lungs.

**Figure 3.**
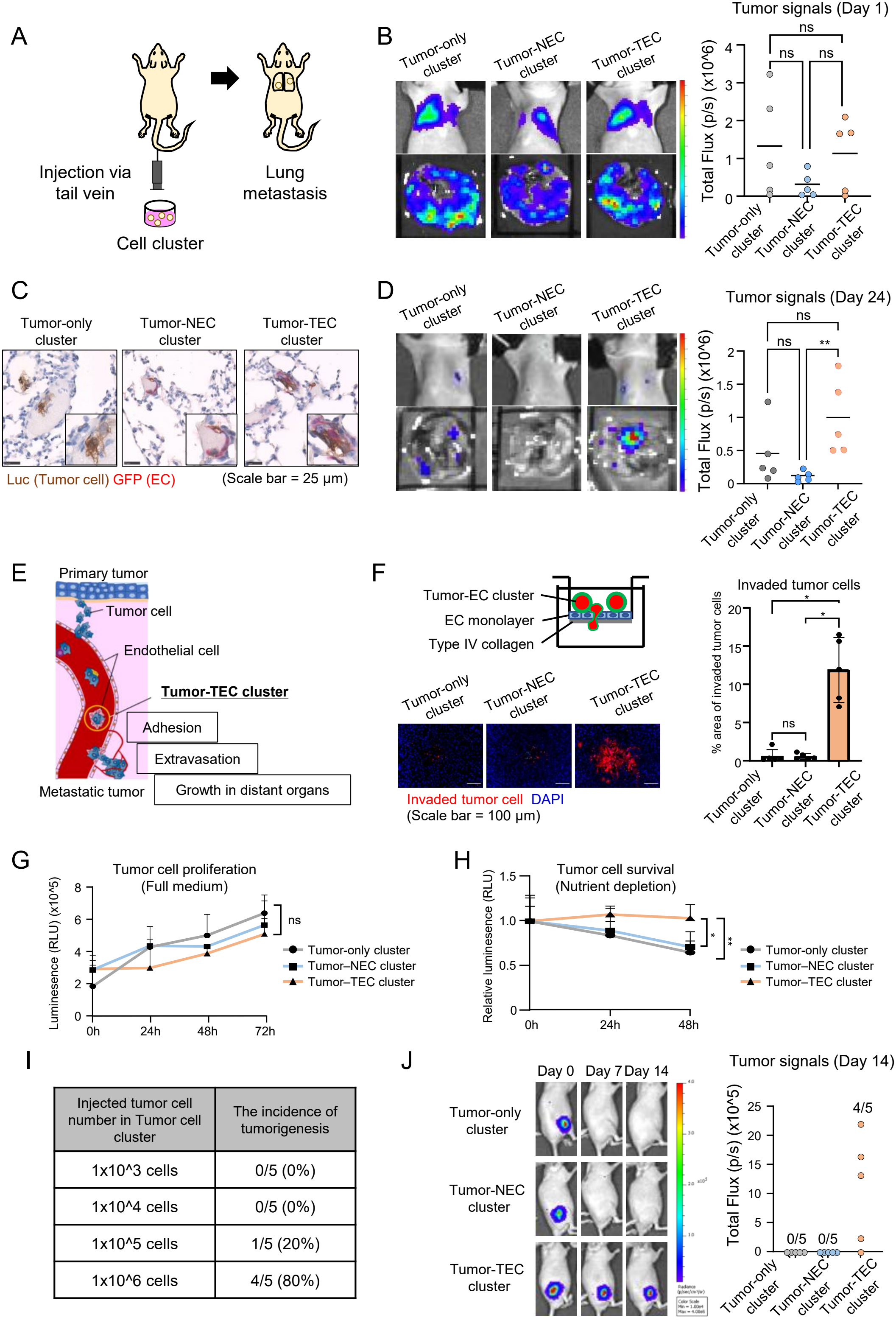
Tumor–TEC clusters promote lung metastasis and tumorigenic potential. (A) Experimental design for the intravenous injection model using Tumor-only, Tumor–NEC, and Tumor–TEC clusters. (B) Bioluminescent signals in the lungs on day 1 after intravenous injection of Tumor-only, Tumor–NEC, or Tumor–TEC clusters, representing initial pulmonary accumulation. Data are shown as individual values with the mean (*n* = 5 mice per group). Statistical analysis was performed on log10-transformed bioluminescence values using one-way ANOVA followed by Tukey’s multiple-comparison test. ns, not significant. (C) Representative lung sections showing luciferase-positive tumor cells and GFP-positive ECs following injection of each cluster. Scale bars, 25 μm. (D) Representative bioluminescence images and quantification of lung metastatic burden based on bioluminescent signals on day 24 after injection. Data are shown as individual values with the mean (*n* = 5 mice per group). Statistical analysis was performed on log10-transformed bioluminescence values using one-way ANOVA followed by Tukey’s multiple-comparison test. \*\**P* < 0.01; ns, not significant. (E) Schematic of the steps involved during tumor extravasation. (F) Transendothelial migration of tumor-only, Tumor–NEC, and Tumor–TEC clusters across an endothelial monolayer. Representative images of the migrated tumor cells are shown. Scale bars, 100 μm. Data are presented as mean ± SD (*n* = 5). Statistical analysis was performed using Welch’s one-way ANOVA followed by Dunnett’s T3 multiple-comparison test. \**P* < 0.05; ns, not significant. (G) Proliferation of luc2-expressing tumor cells in Tumor-only, Tumor–NEC, and Tumor–TEC clusters under standard culture conditions, which were assessed by luciferase activity as a surrogate measure of viable tumor cell number. Data are presented as mean ± SD (*n* = 3 independent wells per condition at each time point). Statistical analysis was performed using ordinary two-way ANOVA (time × cluster type interaction, *P* = 0.5541; cluster type, *P* = 0.3566). (H) Survival of luc2-expressing tumor cells in Tumor-only, Tumor–NEC, and Tumor–TEC clusters under nutrient-restricted conditions assessed by luciferase activity as a surrogate measure of viable tumor cell number. Luciferase signals were normalized to the mean value at 0 h for each group. Data are presented as mean ± SD (*n* = 5–6 independent wells per condition). Statistical analysis of the 24- and 48-h values was performed using ordinary two-way ANOVA followed by Tukey’s multiple-comparison test. The 0-h values are shown as the normalization reference and were not included in the statistical analysis. \**P* < 0.05; \*\**P* < 0.01. (I) Incidence of tumorigenicity following subcutaneous implantation of Tumor-only clusters in mice with limited cell numbers. *n* = 5. (J) Representative bioluminescence images at days 0, 7, and 14 after the implantation of Tumor-only, Tumor–NEC, or Tumor–TEC clusters, and quantification of tumor signals at day 14. Individual total flux values are shown for each mouse. Mice without detectable bioluminescent signals are plotted at zero. The numbers above each group indicate the proportion of mice with detectable tumor signals on day 14. *n* = 5 mice per group.

We next examined which steps of the metastatic process might contribute to the increased metastatic potential of Tumor–TEC clusters (Fig. 3E). The three cluster types showed comparable adhesion to an endothelial monolayer (Supplementary Fig. 2A). By contrast, Tumor–TEC clusters exhibited increased transendothelial migration compared with Tumor-only and Tumor–NEC clusters (Fig. 3F), indicating that association with TECs facilitates the passage of tumor cells across an endothelial barrier.

In forming metastatic lesions, tumor cells must survive and grow in the organ in which they have metastasized. No significant differences in tumor proliferation were observed among the three tumor cluster groups under standard culture conditions (Fig. 3G). However, under nutrient-restricted conditions, tumor cells within Tumor–TEC clusters showed increased survival compared with those in other groups (Fig. 3H). Given that the ability of a limited number of tumor cells to initiate tumor growth may contribute to metastatic colonization, tumorigenic potential was assessed in vivo. To establish a limiting cell number for this assay, Tumor-only clusters containing a decreasing number of OS-RC-2 tumor cells were subcutaneously transplanted. Tumors developed in 80% of mice receiving 1 × 10^6^ tumor cells and 20% of those receiving 1 × 10^5^ cells, whereas no tumors developed from 1 × 10^4^ cells or fewer cells (Fig. 3I). Therefore, the tumorigenic potential of Tumor-only, Tumor–NEC, and Tumor–TEC clusters containing 1 × 10^4^ tumor cells was compared. Bioluminescent signals were comparable immediately after tumor cluster transplantation, whereas persistent tumor signals at days 7–14 were detected only in mice receiving Tumor–TEC clusters (Fig. 3J). These results indicate that association with TECs enhances the tumorigenic potential of a limited number of tumor cells.

### Association with TECs activates invasion-related programs in RCC cells

To investigate the mechanism underlying the enhanced metastatic potential of Tumor–TEC clusters, tumor cells and ECs were isolated from each cluster type by flow cytometry and subjected to microarray-based gene expression and pathway analyses (Fig. 4A). Ingenuity pathway analysis (IPA) revealed the enrichment of pathways associated with cell survival and invasion in tumor cells isolated from Tumor–TEC clusters compared with those from Tumor-only and Tumor–NEC clusters (Fig. 4B, Supplementary Fig. 3A), which is consistent with the functional phenotypes observed in Fig. 3. Canonical pathway analysis further identified the “Regulation of the Epithelial Mesenchymal Transition By Growth Factor Pathway” as an activated pathway in tumor cells from Tumor–TEC clusters (Fig. 4C, Supplementary Fig. 3B). Within this pathway, the genes associated with cell–cell adhesion were downregulated, whereas those associated with epithelial mesenchymal transition (EMT) and mesenchymal cell activation were upregulated (Fig. 4D, Supplementary Fig. 3C). The differential expression of representative genes identified by these analyses was further validated by qRT-PCR (Fig. 4E).

**Figure 4.**
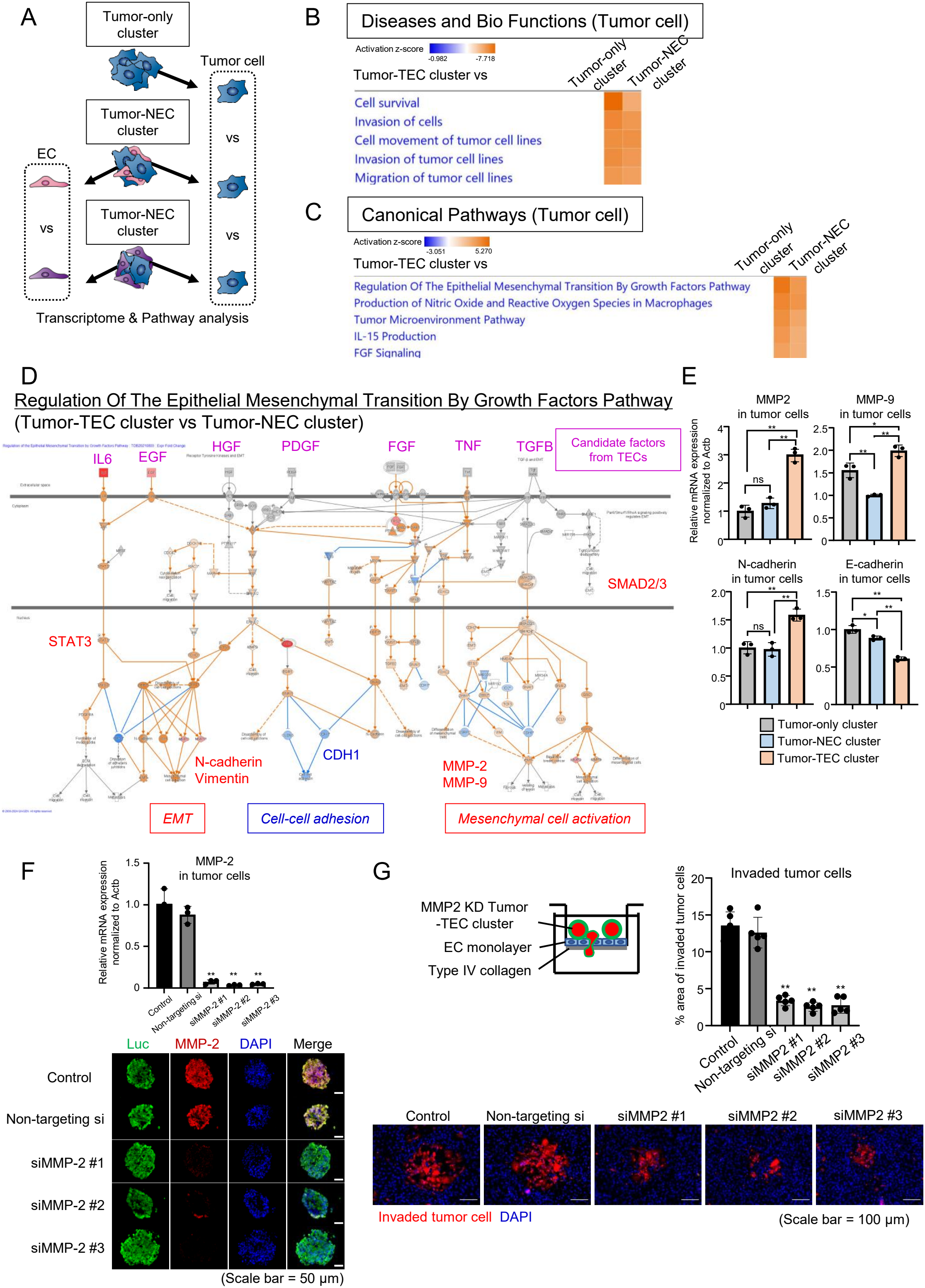
Association with TECs activates invasion-related transcriptional programs in RCC cells. (A) Schematic representation of the experimental workflow. Tumor-only, Tumor–NEC, and Tumor–TEC clusters were dissociated, and tumor cells and ECs were separated by fluorescence-activated cell sorting for subsequent microarray-based gene expression analysis. (B) The selected Diseases and Bio functions and canonical pathways are shown; the extended IPA results are provided in Supplementary Fig. 3A. (C) Heatmap showing the top five activated canonical pathways identified by IPA in tumor cells isolated from Tumor–TEC clusters compared with Tumor-only and Tumor–NEC clusters. The colors indicate IPA activation *z*-scores. (D) Detailed IPA pathway map of “Regulation of the Epithelial Mesenchymal Transition by Growth Factors,” the top activated canonical pathway shown in (C). The node and edge colors indicate the predicted biological activity states based on the IPA *z*-score algorithm rather than individual gene expression levels. Orange indicates the predicted activation; blue indicates the predicted inhibition, and gray indicates that the activity state could not be predicted. (E) qRT-PCR validation of the selected genes identified by microarray analysis in tumor cells isolated from Tumor-only, Tumor–NEC, and Tumor–TEC clusters. Data are presented as mean ± SD (*n* = 3). Statistical analyses were performed separately for each gene using one-way ANOVA followed by Tukey’s multiple-comparison test. \**P* < 0.05; \*\**P* < 0.01; ns, not significant. (F) MMP2 mRNA expression in tumor cells transfected with nontargeting siRNA or three independent siRNAs targeting MMP2 was evaluated by qRT-PCR (top). Data are presented as mean ± SD (*n* = 3). Statistical analysis was performed using one-way ANOVA followed by Dunnett’s multiple-comparison test, with nontargeting siRNA as the control. \*\**P* < 0.01. Representative immunofluorescence images showing MMP-2 expression following MMP2 knockdown (bottom). Luciferase-positive tumor cells were detected using an antiluciferase antibody (Luc; green), and MMP-2 and nuclei (DAPI) were visualized in red and blue, respectively. Scale bars, 50 μm. (G) Transendothelial migration of Tumor–TEC clusters following MMP2 knockdown in tumor cells using three independent siRNAs. The invaded tumor cell area was quantified after transendothelial migration. Data are presented as mean ± SD (*n* = 5). Statistical analysis was performed using one-way ANOVA followed by Dunnett’s multiple-comparison test, with siControl as the reference group. \*\**P* < 0.0001.

Among these genes, MMP-2 has received particular attention, which was highly expressed in tumor cells within the Tumor–TEC cluster (Fig. 4E). The knockdown of MMP2 in tumor cells of Tumor–TEC clusters significantly reduced transendothelial migration (Figs. 4F, G). Collectively, the association of TECs in heterotypic CTC clusters promotes an invasion-related transcriptional program in tumor cells, which includes MMP2, thereby enhancing the transendothelial migration of tumor–TEC clusters.

### TEC-derived angiocrine signals regulate tumor cell phenotypes within Tumor–TEC clusters

To identify TEC-derived factors that may contribute to the transcriptional and functional changes observed in Tumor–TEC clusters, we examined candidate ligands within the “Regulation of the Epithelial Mesenchymal Transition by Growth Factors” pathway identified by IPA (Fig. 4D, Table 2). Among these candidates, the expression level of Tgfb2 and Fgf1 was fivefold higher in TECs than in NECs in transcriptomic analysis. qRT-PCR analysis of ECs isolated after cluster formation confirmed the significantly higher expression level of Tgfb2 and Fgf1 in ECs from Tumor–TEC clusters than in those from Tumor–NEC clusters (Fig. 5A). Whether these factors regulate MMP2 expression in tumor cells was also examined. Treating tumor-only clusters with recombinant TGFβ2 increased MMP2 expression and induced a rougher cluster morphology, whereas recombinant FGF1 produced only modest and non-dose-dependent changes in MMP2 expression despite increasing cluster size (Fig. 5B). Based on these findings, we focused on TGFβ2 as a candidate TEC-derived factor that is responsible for MMP2 induction in tumor cells. TGFβ2-induced MMP2 expression was suppressed by pharmacological inhibition of TGFβ receptor signaling (Fig. 5C). Recombinant TGFβ2 also induced SMAD2/3 phosphorylation (Fig. 5D) and increased the expression level of additional EMT-related genes (Figs. 5E, 5F, Supplementary Fig. 4A), which is consistent with the activation of canonical TGFβ signaling in tumor cells. To determine whether TEC-derived TGFβ2 contributes functionally to the enhanced transendothelial migration of Tumor–TEC clusters, TGFB2 expression was knocked down in TECs before cluster formation. TGFβ2 depletion in TECs significantly reduced transendothelial migration (Fig. 5G, Supplementary Fig. 4B, C), thereby supporting the functional contribution of TEC-derived TGFβ2 to this phenotype. These findings support a model in which TEC-derived TGFβ2 induces an invasion-associated tumor cell program involving MMP2 and contributes to the enhanced transendothelial migration of Tumor–TEC clusters.

**Figure 5.**
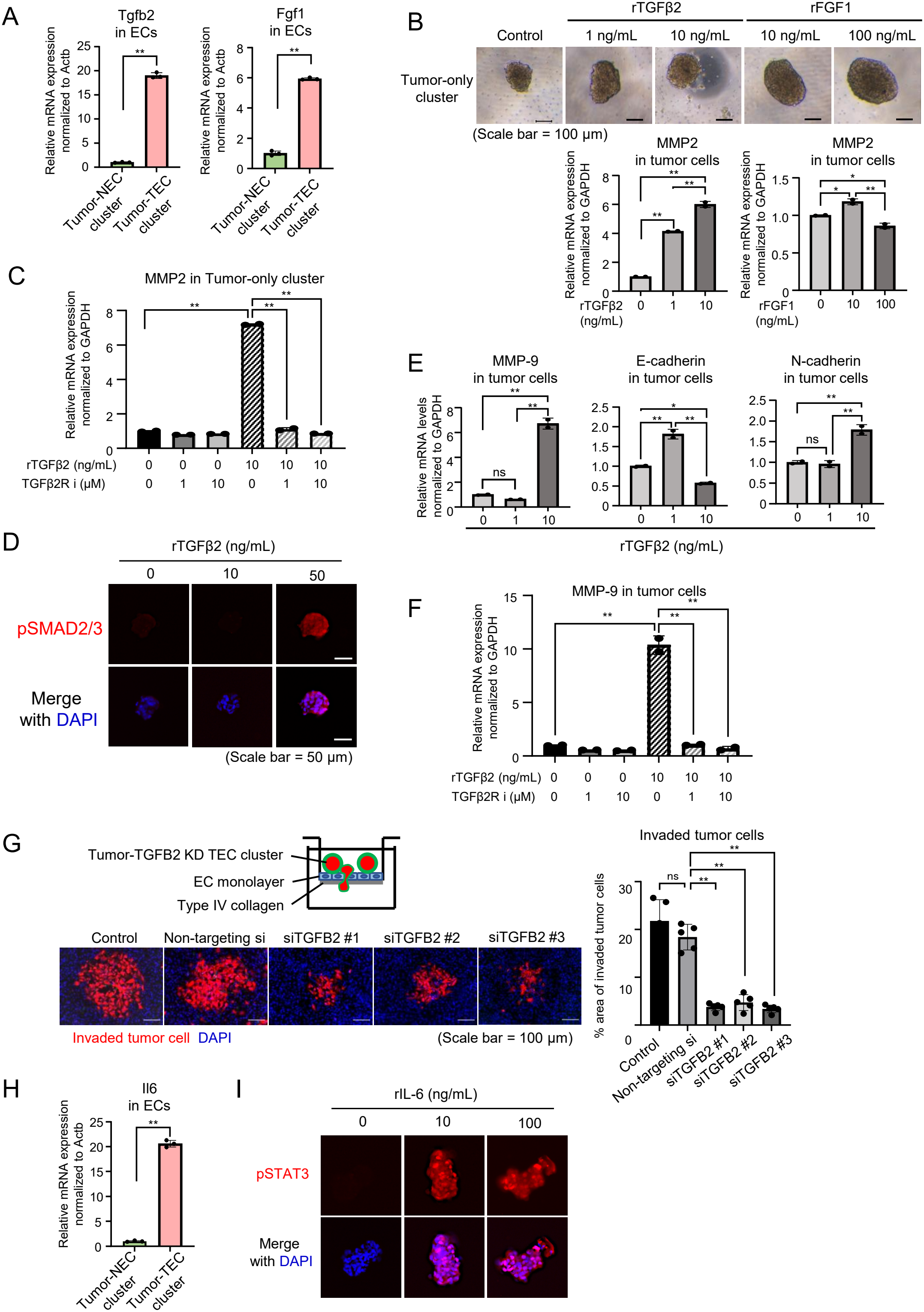
TEC-derived angiocrine signals regulate tumor cell phenotypes within Tumor–TEC clusters. (A) The expression of Tgfb2 and Fgf1 was evaluated in ECs isolated from Tumor–TEC and Tumor–NEC clusters by qRT-PCR. Data are presented as mean ± SD (*n* = 3). Statistical analyses were performed separately for each gene using two-tailed unpaired Student’s *t*-test. \*\**P* < 0.01. (B) Representative images of Tumor-only clusters following treatment with recombinant TGFβ2 or FGF1 at the indicated concentrations, together with qRT-PCR analysis of MMP2 expression in tumor cells. Data are presented as mean ± SD (*n* = 3). Statistical analyses were performed separately for each treatment using one-way ANOVA followed by Tukey’s multiple-comparison test. \**P* < 0.05; \*\**P* < 0.01. Scale bars, 100 μm. (C) Effect of TGFβ receptor inhibition on TGFβ2-induced MMP2 expression in tumor cells as determined by qRT-PCR. Data are presented as mean ± SD (*n* = 3). Statistical analysis was performed using two-way ANOVA followed by Tukey’s multiple-comparison test. \*\**P* < 0.01. (D) Immunostaining of SMAD2/3 phosphorylation following TGFβ2 stimulation. Scale bars, 50 μm. (E) Expression of EMT-related genes was evaluated by qRT-PCR in Tumor-only clusters following treatment with recombinant TGFβ2 at the indicated concentrations. Data are presented as mean ± SD (*n* = 3). Statistical analyses were performed separately for each gene using one-way ANOVA followed by Tukey’s multiple-comparison test. \**P* < 0.05; \*\**P* < 0.01; ns, not significant. (F) Effect of TGFβ receptor inhibition on TGFβ2-induced MMP9 expression in tumor cells, as determined by qRT-PCR. Data are presented as mean ± SD (*n* = 3). Statistical analysis was performed using two-way ANOVA followed by Tukey’s multiple-comparison test. \*\**P* < 0.01. (G) Transendothelial migration of Tumor–TEC clusters following TGFβ2 knockdown in TECs using three independent siRNAs. The invaded tumor cell area was quantified after transendothelial migration. Data are presented as mean ± SD (*n* = 5). Statistical analysis was performed using one-way ANOVA followed by Dunnett’s multiple-comparison test, with siControl as the reference group. \*\**P* < 0.0001; ns, not significant. (H) The expression of Il6 was evaluated in ECs isolated from Tumor–TEC and Tumor–NEC clusters by qRT-PCR. Data are presented as mean ± SD (*n* = 3). Statistical analysis was performed using two-tailed unpaired Student’s *t*-test. \*\**P* < 0.01. (I) Immunostaining of STAT3 phosphorylation following IL-6 stimulation.

**Table 2.** Expression of ligands included in the IPA canonical pathway “Regulation of the Epithelial Mesenchymal Transition by Growth Factors”.

| **GeneName** | **Accession ID** | **Signal (NEC)** | **Signal (TEC)** | **Fold change (TEC/NEC)** |
|---|---|---|---|---|
| Fgf1 | NM_010197 | 32.41819813 | 1153.382242 | 35.5782341 |
| Tgfb2 | NM_009367 | 89.55468483 | 1274.663745 | 14.23335638 |
| Tgfb2 | NM_001329107 | 273.637283 | 3873.636867 | 14.15610046 |
| Fgf1 | NM_010197 | 1.152122971 | 13.64802132 | 11.84597622 |
| Tgfa | NM_031199 | 4.205068203 | 29.56732866 | 7.031355315 |
| Tnf | NM_013693 | 1.570240956 | 10.66063892 | 6.789173903 |
| Fgf11 | NM_001362624 | 1.118778939 | 5.858784966 | 5.236767304 |
| Fgf11 | NM_001291104 | 3.990227492 | 18.90493128 | 4.737807887 |
| Fgf1 | NM_010197 | 10.38886903 | 48.08648941 | 4.62865489 |
| Pdgfb | ENSMUST00000229168.1 | 30.17427076 | 138.1381215 | 4.578010272 |
| Pdgfc | NM_001357746 | 350.774971 | 1581.483732 | 4.508542121 |
| Pdgfc | ENSMUST00000143721.1 | 3.972260672 | 12.34435884 | 3.107640675 |
| Il6 | NM_031168 | 115.410318 | 293.7791095 | 2.545518587 |
| Pdgfd | NM_027924 | 1.793885986 | 4.470510853 | 2.492081931 |
| Fgf13 | NM_001290414 | 1.848956906 | 4.310830089 | 2.331493003 |
| Fgf17 | NM_008004 | 5.307837489 | 11.82168927 | 2.227213869 |
| Pdgfd | NM_027924 | 8.742600649 | 16.65118561 | 1.904603251 |
| Tgfa | ENSMUST00000193710.1 | 16.56915357 | 30.41299518 | 1.835518939 |
| Fgf6 | NM_010204 | 1.714040027 | 3.08836571 | 1.801804895 |
| Fgf3 | NM_008007 | 11.34040925 | 19.5646175 | 1.72521265 |
| Tgfb1 | NM_011577 | 236.3890339 | 367.9403278 | 1.55650337 |
| Tnf | NM_013693 | 25.7615519 | 39.57073616 | 1.536038525 |
| Fgf18 | NM_008005 | 179.6351044 | 275.3315259 | 1.532726728 |
| Fgf21 | NM_020013 | 1.090322973 | 1.465533961 | 1.344128297 |
| Tgfb1 | NM_011577 | 1815.918828 | 2349.890799 | 1.294050572 |
| Fgfbp3 | NM_028263 | 40.25650443 | 50.34072189 | 1.250499083 |
| Tgfb1i1 | NM_001289550 | 56.13262802 | 69.62299639 | 1.240330247 |
| Tgfb3 | NM_009368 | 2252.276133 | 2776.031071 | 1.232544727 |
| Fgf3 | ENSMUST00000105898.1 | 7.22530205 | 8.710698431 | 1.2055826 |
| Fgf12 | NM_001276420 | 15.68723083 | 18.84786231 | 1.201477973 |
| Egf | NM_010113 | 26.6397456 | 30.84090082 | 1.157702528 |
| Fgf2os | XR_376290 | 7.068949326 | 8.137317598 | 1.15113537 |
| Fgf15 | NM_008003 | 1.653448029 | 1.886626909 | 1.141025829 |
| Pdgfb | NM_011057 | 892.8097673 | 1010.243252 | 1.131532482 |
| Fgf23 | NM_022657 | 5027.264917 | 5405.153972 | 1.075167922 |
| Fgf22 | ENSMUST00000219228.1 | 3.694705055 | 3.785413233 | 1.024550858 |
| Tgfb1i1 | NM_001289550 | 1109.360079 | 1072.529787 | 0.966800417 |
| Fgf16 | NM_030614 | 1.218873969 | 1.161913041 | 0.953267582 |
| Fgf12 | NM_183064 | 1.208253974 | 1.144438986 | 0.947184127 |
| Fgf8 | NM_010205 | 37.38545017 | 35.36709946 | 0.946012401 |
| Fgf20 | NM_030610 | 1.113266952 | 1.049765941 | 0.942959763 |
| Fgfbp1 | NM_001271616 | 1.148314945 | 1.079416994 | 0.940000824 |
| Fgf2os | XR_376290 | 1.063876986 | 1 | 0.939958297 |
| Fgfbp1 | NM_001271616 | 1.162135959 | 1.089555978 | 0.937546051 |
| Fgf3 | NM_008007 | 1.100206964 | 1.027181984 | 0.933626143 |
| Fgf4 | NM_010202 | 1.073397989 | 1 | 0.9316209 |
| Fgf12 | NM_183064 | 1.077929971 | 1 | 0.92770405 |
| Fgf12 | NM_183064 | 1.180557958 | 1.091426963 | 0.924500958 |
| Fgf13 | NM_001290414 | 1.172595024 | 1.076115014 | 0.917720945 |
| Fgf11 | NM_010198 | 18.44923384 | 15.92558761 | 0.863211326 |
| Fgf22 | NM_023304 | 3.190268833 | 2.672739071 | 0.837778636 |
| Pdgfa | NM_001363271 | 16461.77177 | 13454.67572 | 0.81732853 |
| Pdgfa | NM_008808 | 2034.645165 | 1561.83464 | 0.767620156 |
| Fgf9 | NM_013518 | 1.589001074 | 1.09001899 | 0.685977504 |
| Fgf6 | ENSMUST00000000187.6 | 71.58814541 | 48.78563833 | 0.681476494 |
| Fgf20 | ENSMUST00000118639.1 | 111.2108702 | 55.03925359 | 0.494908937 |
| Fgf2 | ENSMUST00000108120.7 | 2.190661079 | 1.039155006 | 0.474356812 |
| Hgf | ENSMUST00000200189.4 | 5.21141881 | 2.267703938 | 0.435141373 |
| Fgf2 | NM_008006 | 42.36819024 | 17.03570798 | 0.402087224 |
| Fgf13 | NM_010200 | 3.232348158 | 1.184265012 | 0.366379163 |
| Fgf14 | NM_207667 | 64.7835131 | 20.62980101 | 0.318442147 |
| Fgf10 | ENSMUST00000146674.1 | 3.571027144 | 1.128162979 | 0.315921144 |
| Fgf2 | NM_008006 | 51.76249668 | 11.97183006 | 0.23128386 |
| Fgf10 | NM_008002 | 13.34492877 | 1.133357061 | 0.084927921 |
| Fgf7 | NM_008008 | 2507.241067 | 205.0073181 | 0.081766098 |
| Tgfbi | NM_009369 | 20589.15499 | 718.6741577 | 0.034905471 |
| Fgf5 | NM_010203 | 32.55596506 | 1 | 0.030716337 |
| Fgf14 | NM_010201 | 51.1760538 | 1.118988981 | 0.02186548 |
| Fgf10 | NM_008002 | 214.3475772 | 1.029199958 | 0.004801547 |

Gene expression data were obtained by DNA microarray analysis of TECs and NECs isolated from clusters formed with tumor cells. Genes belonging to the ligand families IL6, EGF, HGF, PDGF, FGF, TNF, and TGF, which are represented in the IPA canonical pathway “Regulation of the Epithelial–Mesenchymal Transition by Growth Factors” (Fig. 4D), were extracted from the microarray dataset and ranked in accordance with the fold change in TECs relative to NECs (TEC/NEC).

Considering that IL-6–JAK–STAT3 signaling was also enriched in tumor cells from tumor–TEC clusters (Fig. 4D), the potential of IL-6 as an additional candidate TEC-derived angiocrine signal was examined. Il6 expression was significantly higher in TECs than in NECs, as confirmed by qRT-PCR (Fig. 5H). Moreover, treating tumor cell clusters with recombinant IL-6 induced STAT3 phosphorylation (Fig. 5I), indicating that tumor cells within clusters are responsive to IL-6 signaling. These findings indicate the potential application of IL-6 as a candidate TEC-derived angiocrine signal that may contribute to the functional changes induced in tumor cells. Collectively, TEC-derived angiocrine signals can modulate tumor cell phenotypes within heterotypic clusters.

### TECs enhance the metastatic potential of tumor cell clusters in an independent melanoma model

To determine whether the contribution of TECs to heterotypic tumor clusters extends beyond RCC, a melanoma model was examined using highly metastatic A375SM cells. Histological analysis of A375SM subcutaneous xenografts revealed tumor cell clusters surrounded by ECs, resembling those observed in RCC tissues (Fig. 6A). Therefore, melanoma Tumor–TEC clusters were generated in vitro using A375SM cells together with either skin-derived NECs or TECs isolated from A375SM xenografts (Fig. 6B). A375SM tumor cells alone did not form well-defined spheroids under these conditions, whereas co-culture with TECs resulted in compact clusters with smooth surfaces (Fig. 6B). Similar to the RCC model, TECs were preferentially localized to the periphery of the clusters, and they surrounded the tumor cells, whereas NECs were intermingled with tumor cells (Fig. 6C). Moreover, A375SM Tumor–TEC clusters maintained their integrity after repeated pipetting, whereas tumor-only clusters were readily disrupted (Fig. 6D). Collagenase treatment disrupted Tumor–TEC clusters (Fig. 6E), which indicates that extracellular matrix components contribute to cluster integrity.

**Figure 6.**
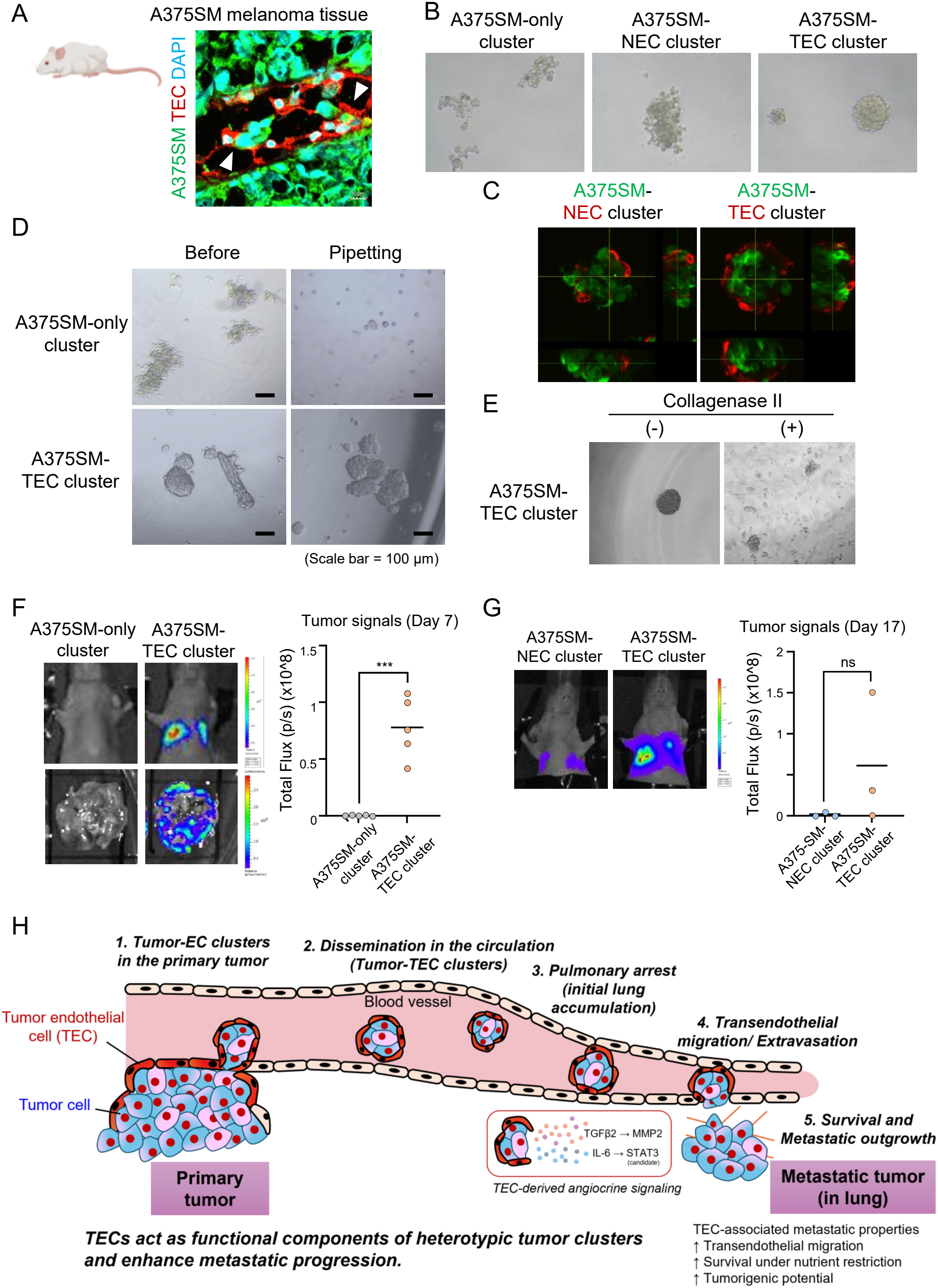
TECs enhance the metastatic potential of tumor cell clusters in an independent melanoma model. (A) Representative immunofluorescence images of tumor cell clusters associated with ECs in subcutaneous highly metastatic A375SM melanoma xenografts. (B) Representative images of A375SM Tumor-only, Tumor–NEC, and Tumor–TEC clusters generated under low-attachment conditions. (C) Representative confocal images with orthogonal views of Tumor–NEC and Tumor–TEC clusters showing the spatial distribution of tumor cells (green) and ECs (red). Orthogonal views of the *z*-stacks are shown to visualize the three-dimensional distribution of ECs within the clusters. (D, E) Representative images of cluster stability and morphology following mechanical disruption by repeated pipetting (100 cycles) (D) or collagenase II (E). Scale bars, 100 μm. (F, G) Representative bioluminescence images and quantification of lung metastatic burden based on bioluminescent signals on days 7 (F) and 17 (G) after injection. Data are shown as individual values with the mean (*n* = 5 mice per group in F and *n* = 3 mice per group in G). Statistical analyses were performed on log10-transformed bioluminescence values using Welch’s unpaired *t*-test. \*\**P* < 0.0001; ns, not significant. (H) Schematic model illustrating the proposed role of TECs as functional components of heterotypic tumor clusters during metastatic progression. Tumor–EC clusters are observed within the primary tumor, and EC-associated tumor clusters can be detected in the circulation. Experimental findings indicate that association with TECs enhances tumor cell properties involved in postarrest metastatic progression, including transendothelial migration, survival under nutrient-restricted conditions, and tumorigenic potential. TEC-derived angiocrine signaling, including the TGFβ2–MMP2 axis and IL-6–STAT3 signaling as a candidate pathway, may contribute to the regulation of tumor cell phenotypes within heterotypic clusters.

Whether association with TECs affected the metastatic potential of A375SM tumor cells was also examined. Following tail-vein injection, A375SM–TEC clusters produced a greater metastatic burden than A375-only or A375SM-NEC clusters (Figs. 6F, G). Thus, the ability of TECs to associate with tumor clusters and enhance their metastatic potential was reproduced in an independent highly metastatic melanoma model, indicating that the functional contribution of TECs to heterotypic tumor clusters is not restricted to RCC.

## Discussion

In this study, TECs formed heterotypic tumor clusters with tumor cells and functionally contributed to their metastatic potential. In clinical RCC specimens, intravascular tumor cell clusters surrounded by ECs were identified, the presence of which was associated with poor clinical outcomes. Evidence supporting the presence of tumor cell clusters associated with EC components in the peripheral blood of patients with RCC was also obtained. Based on these clinical observations, heterotypic tumor clusters were experimentally reconstructed using TECs, and the results showed that TEC-containing clusters exhibited greater metastatic potential than those containing NECs. Furthermore, association with TECs was accompanied with changes in the expression of invasion-related genes in tumor cells, partly involving TEC-derived TGFβ2 and tumor cell MMP2. Collectively, TECs contribute to hematogenous metastasis not only as components of tumor vasculature but also as functional constituents of heterotypic tumor clusters (Fig. 6H).

Circulating tumor cell clusters exist not only as homotypic clusters composed exclusively of tumor cells but also as heterotypic clusters containing nonmalignant cells, such as platelets, immune cells, and fibroblasts. These cellular partners influence CTC survival and metastatic potential (17,18,23). ECs have also been implicated as cellular partners of tumor cells during hematogenous dissemination. Sugino et al. reported EC-covered tumor emboli, in which tumor cell aggregates were surrounded by ECs, in several human cancer types, including RCC, and proposed an invasion-independent metastatic pathway (19). This study provided important evidence indicating that EC-associated tumor cell aggregates may contribute to hematogenous metastasis. However, these findings were based on two-dimensional observations of histological sections, and whether similar structures exist in the circulation remained unclear. Furthermore, Kats-Ugurlu et al. identified multicellular tumor fragments associated with vessel wall elements in the renal veins of patients with RCC and reported an association between their presence and pulmonary metastasis (21). These findings provided clinical support for the potential involvement of intravascular tumor cell aggregates in metastasis. Nevertheless, observations within the renal vein do not necessarily establish their presence in peripheral circulation, and the functional significance of EC-associated tumor cell aggregates remained unclear. In the present study, multicellular clusters containing EC-associated components in the peripheral blood of patients whose primary tumors exhibited Tumor–EC clusters were also detected, providing additional evidence supporting the presence of such heterotypic clusters in the circulation.

Regarding the functional involvement of ECs, Yadav et al., reported that adhesion between tumor cells and Bcl-2-overexpressing ECs enhanced tumor cell resistance to anoikis and promoted experimental lung metastasis in a mouse model (22). Although this study supports the concept that interactions with ECs can influence the metastatic potential of tumor cells, it did not investigate the formation, organization, or function of multicellular clusters composed of tumor cells and ECs. Thus, the functional contribution of ECs to metastasis within clinically observed Tumor–EC clusters has remained unclear. During intravasation from the primary tumor, tumor cells come into contact with TECs lining the tumor vasculature, raising the possibility that TECs contribute to the formation of EC-surrounded tumor cell aggregates observed within blood vessels. Based on these pathological observations and tumor cell intravasation, heterotypic tumor clusters were reconstructed using TECs isolated from tumor tissues, and their functional properties were investigated. The results showed that TECs preferentially localized to the periphery of tumor cell clusters, forming a distinct cluster organization compared with NECs. Moreover, TEC-containing clusters exhibited greater metastatic potential than NEC-containing clusters, indicating that TECs not only serve as structural components of these clusters but also functionally contribute to tumor cell metastasis. These findings extend previous clinicopathological observations and experimental evidence of EC-mediated metastatic promotion, providing further support for the biological significance of Tumor–EC clusters.

To investigate the presence of multicellular tumor clusters containing nonmalignant cells in the peripheral blood of patients, a DLD microfluidic device was employed. CTC detection methods based on cell surface markers may fail to capture tumor cells with a low marker expression level or heterotypic clusters containing nonmalignant cells. By contrast, the DLD device enables the isolation of multicellular clusters based on physical properties, such as size, independently of cell surface marker expression. Using this approach, multicellular clusters were detected in the peripheral blood of patients with RCC, with findings supporting the presence of EC components associated with tumor cells. Notably, the detection of similar clusters in the peripheral blood of patients whose primary tumors contained Tumor–EC clusters complements the morphological findings in histological sections and provides important evidence supporting the existence of heterotypic clusters containing tumor cells and EC-associated components in the circulation.

In our in vitro model, TECs derived from RCC and melanoma preferentially localized to the periphery of tumor cell clusters, whereas NECs intermingled with tumor cells. This peripheral organization of TECs within tumor cell clusters resembles the morphology of EC-covered tumor emboli previously reported in human cancers (19), thereby supporting the notion that our model recapitulates certain aspects of the spatial organization of Tumor–EC clusters observed in patient specimens.

Tumor endothelial cells (TECs) are a heterogeneous cell population, and their phenotypes vary depending on the tumor microenvironment from which they originate. Previously, TECs derived from highly metastatic tumors (HM-TECs) have been reported to exhibit more pronounced proangiogenic and stem-like phenotypes than TECs derived from low-metastatic tumors (LM-TECs) (13). Furthermore, Biglycan, which is highly expressed in HM-TECs, has been shown to promote tumor cell intravasation and pulmonary metastasis (15). In the melanoma model used in the present study, HM-TECs (SM-ECs) were preferentially localized to the periphery of tumor cell clusters, whereas LM-TECs (P-ECs) intermingled with tumor cells, similar to NECs (Supplementary Figs. 5A-C). These findings indicate that the spatial organization of Tumor–EC clusters may be influenced not only by the presence of ECs but also by their tumor-associated phenotypes.

The enhanced metastatic potential of Tumor–TEC clusters cannot be explained solely by increased delivery to the lungs or initial vascular arrest. Lung accumulation 24 h after intravenous injection was comparable among Tumor-only, Tumor–NEC, and Tumor–TEC clusters, with no apparent differences in cluster size. Furthermore, no significant differences were observed in adhesion to endothelial monolayers. Although multicellular tumor clusters can be physically trapped in pulmonary microvessels because of their size, this process is unlikely to account for the enhanced metastatic potential of Tumor–TEC clusters. By contrast, lung metastatic burden was increased in the Tumor–TEC cluster group on day 24, indicating that their metastatic advantage may involve processes occurring after initial vascular arrest. Tumor–TEC clusters exhibited greater transendothelial migration than Tumor-only and Tumor–NEC clusters. They also showed enhanced survival under nutrient-restricted conditions and increased tumorigenic potential when implanted at limiting cell numbers. These properties may facilitate extravasation following entrapment in pulmonary microvessels, as well as subsequent survival and growth at metastatic sites. Furthermore, TEC-containing clusters exhibited enhanced pulmonary metastasis in a melanoma model, indicating that the metastasis-promoting effects of TECs may not be restricted to RCC. Collectively, association with TECs may promote extravasation and subsequent survival and growth at metastatic sites, rather than enhancing the initial pulmonary arrest of tumor clusters. However, longitudinal tracking of individual clusters is necessary to clarify the direct contribution of TECs to these processes.

To investigate the molecular basis underlying the enhanced metastatic potential of Tumor–TEC clusters, the mechanism by which association with TECs influences tumor cell phenotypes was examined. Tumor cells isolated from Tumor–TEC clusters exhibited changes in the expression of genes associated with EMT and invasion. Endothelial cells can actively regulate surrounding cells through angiocrine signaling rather than merely serving as structural components of blood vessels (24). Previously, TEC-derived Biglycan has been reported to promote tumor cell migration and intravasation, thereby enhancing metastasis (15). Recently, TEC-derived PDGF-C has also been reported to promote tumor cell chemotaxis and invasion (25). Together, these studies support the concept that TECs can regulate metastasis-associated tumor cell phenotypes through angiocrine signaling. Our findings indicate that these functions of TECs may extend beyond the perivascular microenvironment of primary tumors to heterotypic tumor clusters. In particular, TECs may continue to regulate tumor cell phenotypes through angiocrine signaling after cluster formation, thereby contributing to the metastasis-promoting properties of these clusters. In our RCC model, TEC-derived TGFβ2 and tumor cell MMP2 were identified as potential mediators of this process. TECs expressed higher levels of TGFβ2 than NECs, and recombinant TGFβ2 activated SMAD2/3 signaling and induced MMP2 expression in tumor cells. Furthermore, the knockdown of TGFβ2 in TECs or MMP2 in tumor cells suppressed the enhanced transendothelial migration of Tumor–TEC clusters. MMP-2 has been implicated in RCC progression, with studies reporting associations between tumor cell MMP2 expression and poor patient survival, as well as between MMP2 activation and metastatic behavior (26,27). These findings support a model in which TEC-derived TGFβ2 induces MMP2 expression in tumor cells, thereby contributing to the enhanced transendothelial migration of Tumor–TEC clusters.

In addition, tumor cells isolated from Tumor–TEC clusters exhibited changes in gene expression associated with IL-6–JAK–STAT3 signaling. The expression level of IL-6 was higher in TECs than in NECs, and recombinant IL-6 induced STAT3 phosphorylation in tumor cells. Previously, EC-derived IL-6 has been shown to activate STAT3 signaling in tumor cells to promote tumor growth and regulate cancer stem cell motility and survival (28,29). IL-6 signaling has also been implicated in RCC progression (30). Although the functional requirement for TEC-derived IL-6 was not directly established in the present study, these observations indicate that IL-6–STAT3 signaling may be a candidate angiocrine pathway operating within tumor–TEC clusters.

Collectively, TECs not only serve as structural components of heterotypic tumor clusters but also regulate metastasis-associated tumor cell phenotypes through angiocrine signaling. These effects may not be restricted to a single molecular pathway, but they may involve multiple angiocrine signals depending on the tumor cell type and TEC phenotype. In this study, the presence of intravascular Tumor–EC clusters in primary tumors was associated with poor PFS in patients with relatively early-stage RCC without distant metastasis. These findings indicate that Tumor–EC clusters may serve as novel pathological markers for assessing the risk of postoperative disease progression. However, this study was retrospective analysis involving a limited number of patients, and the relationship between Tumor–EC clusters and established clinicopathological factors requires further investigation. Studies involving larger, independent cohorts of patients with RCC without distant metastasis, with appropriate adjustment for established prognostic factors such as tumor stage and grade, needed to be conducted in the future to determine the prognostic value of Tumor–EC clusters. In addition, our in vitro cluster model does not fully recapitulate the formation of Tumor–EC clusters in vivo. The mechanism underlying the peripheral localization of ECs within these clusters and whether their spatial organization directly contributes to metastatic promotion remain unclear. Therefore, studies examining cluster formation and metastatic behavior in vivo needed to be conducted in the future to address these questions.

In recent years, various technologies have been developed for the detection of CTCs and CTC clusters, including cell surface marker-based methods, such as CellSearch, and marker-independent approaches that exploit physical properties such as cell size and deformability (31,32). Microfluidic devices designed to capture CTC clusters while preserving their structural integrity have also been reported (33). Nevertheless, CTC clusters exhibit considerable heterogeneity in size and cellular composition, and the efficient recovery of diverse cluster populations, as well as the accurate identification and quantification of their constituent cells, remains challenging. In the present study, a DLD microfluidic device was used to detect multicellular clusters containing EC-associated components in the peripheral blood of patients with RCC. To evaluate the clinical utility of such heterotypic clusters as biomarkers, further validation of recovery efficiency across clusters of different sizes and cellular compositions, improvements in sample-processing throughput, and standardization of methods for identifying and quantifying their cellular components will be necessary.

Similarly, the introduction of digital pathology and AI-based image analysis may enable more objective and large-scale assessment of Tumor–EC clusters in primary tumor tissues. Therefore, establishing reliable methods for detecting and quantifying Tumor–EC clusters in tumor tissues and peripheral blood, together with the validation of their association with clinical outcomes in larger patient cohorts, may facilitate their development as novel markers for assessing the risk of disease progression. Furthermore, elucidating the mechanism underlying Tumor–EC cluster formation and TEC-mediated metastatic promotion may promote the identification of novel therapeutic targets for hematogenous metastasis.

## Methods

### Study approval

Studies involving human participants were conducted in accordance with the ethical principles of the Declaration of Helsinki and relevant national and international regulations. The protocol was approved by the Institutional Ethics Committee of Hokkaido University, and written informed consent was obtained from all patients before surgery (approval numbers 015-0423 and 019-0273). All experimental animal procedures were approved by the Hokkaido University Animal Committee (permission numbers 18-0050 and 23-0085) and were conducted in accordance with institutional guidelines.

### Human RCC specimens and patient cohort

Tumor tissues were obtained from 256 patients aged 20 years or older with T1–T2 RCC who underwent surgical resection between 2000 and 2015 at Hokkaido University Hospital and had no evidence of metastasis before surgery (Table 1). Blood was collected from patients who were clinically diagnosed with RCC at the Hokkaido University Hospital. The final diagnosis of the cases was confirmed by pathological examination of formalin-fixed surgical specimens.

### Immunohistochemical analysis of human RCC specimens

The paraffin-embedded tissues were sliced at 4-μm thickness, and hematoxylin and eosin (H&E) staining was performed for histopathological examination. Tissue sections were deparaffinized, rehydrated, washed, and stained with a Carrazzi’s Hematoxylin Solution (Muto Chemical Co., Ltd.) and eosin (Muto Chemical Co., Ltd.). For immunostaining of CD31 and CA9, the sections were incubated at 95°C for 30 min in a Tris-EDTA buffer for antigen retrieval. Endogenous peroxidase activity was blocked by 0.5% H_2_O_2_ (Sigma-Aldrich) for 10 min. The sections were incubated with a blocking solution containing 5% goat serum in phosphate-buffered saline (PBS) for 60 min to eliminate nonspecific reactions. The processed sections were stained overnight at 4°C with two primary antibodies: mouse anti-CD31 antibody (Leica Biosystems, NCL-CD31-1A10, diluted at 1:100) and rabbit anti-human CA9 antibody (Novus Biologicals NB100-417, diluted at 1:1000). Subsequently, the sections were incubated with an HRP-labeled anti-mouse secondary antibody (DAKO, P0447, diluted at 1:100) or an alkaline phosphatase (AP)-labeled anti-rabbit secondary antibody (DAKO, P0448, 1:100) at room temperature for 60 min. The liquid DAB+ Substrate Chromogen System (DAKO, K3468) was used for HRP color development, and the Vulcan Fast Red Chromogen Kit2 (Biocare Medical, BRR805AS) was used for AP color development. Then, the sections were counterstained with Mayer’s hematoxylin (Muto Chemical Co., Ltd.).

### Histopathological evaluation of Tumor–EC clusters in human RCC

For each RCC, representative tumor sections, including the largest available cross-sectional area, were selected for histopathological evaluation. The selected tissue sections were subjected to H&E staining and immunohistochemistry for CD31. A Tumor–EC cluster was defined as an intravascular aggregate comprising three or more tumor cells located within a vascular lumen and surrounded by CD31-positive ECs. H&E- and CD31-stained sections were independently evaluated by two investigators who were blinded to the patients’ clinical information and outcomes. Following the independent assessments, the stained sections were collectively reviewed by the investigators involved in the histological evaluation, and the final classification was determined by consensus. A case is classified as Tumor–EC cluster-positive if one cluster met the aforementioned criteria within the examined sections. Cases lacking such clusters were designated as Tumor–EC cluster-negative. All cases classified as tumor–EC cluster-positive were subsequently subjected to double immunohistochemical staining for CA9 and CD31 to confirm that the clusters consisted of CA9-positive tumor cells surrounded by CD31-positive ECs.

### Peripheral blood collection from patients with RCC

A total of 48 patients with RCC were included in the study. Blood samples were collected from these patients between December 2021 and March 2024. Prior to tumor resection, 5 mL of peripheral blood was collected intraoperatively into heparin-containing blood collection tubes. Whole-blood samples were processed expeditiously after collection using the DLD device. Patients were enrolled in the study when blood collection was deemed clinically feasible by the treating physicians, informed consent had been obtained, and immediate sample processing was feasible. Consequently, the study cohort did not represent consecutive patients with RCC who were treated during the study period.

### Isolation and characterization of circulating multicellular clusters using a DLD microfluidic device

A deterministic lateral displacement (DLD) wall microfluidic device was fabricated using standard soft lithography (34). The DLD wall device was fabricated as previously described with minor modifications (Fig. 1D). The channel height was 100 µm, and the gap between the wall structures was designed to be 45 µm (35,36). Briefly, SU-8 3050 (Nihon Kayaku Co., Ltd., Tokyo, Japan) was poured onto a 3-inch silicon wafer and spin-coated to form a 100-µm-thick SU-8 layer. After soft baking, the SU-8-coated wafer was exposed to UV light using a maskless aligner (PALET DDB-701-DL4, NEOARK Corporation, Tokyo, Japan). The wafer was post-baked and then immersed in SU-8 developer (Sigma-Aldrich, St. Louis, MO, USA) to remove the uncured SU-8. The wafer was treated with trichloro(1H,1H,2H,2H-tetradecafluoro-n-octyl)silane (Tokyo Chemical Industry Co., Ltd., Tokyo, Japan) overnight and used as a master mold. Poly(dimethylsiloxane) (PDMS) (Dow Toray Co., Ltd., Tokyo, Japan) was cast onto the mold, cured at 70 °C for 1 h, and peeled off the mold to obtain a replica PDMS substrate. Inlet and outlet holes were punched in the PDMS substrate using a 1.5-mm biopsy punch. The PDMS substrate was then bonded to a glass slide by oxygen plasma treatment (CUTE-1MP/R, Femto Science, Gwangju, Korea). Finally, PFA tubing (1/16 in. o.d., 0.75 mm i.d.) was connected to the inlet and outlet and fixed with epoxy adhesive.

Five milliliters of undiluted whole blood collected in heparin-containing tubes was introduced into the DLD device using an electric pump. The buffer and blood sample were delivered at flow rates of 800 and 100 μL/min, respectively. Sample flow through the device was monitored in real time using a BZ-X810 microscope equipped with BZ-X800 Analyzer software (Keyence, Osaka, Japan). The fraction containing larger particles, including multicellular clusters, was collected in a 15-mL conical tube for subsequent analysis. For lectin staining, the unfixed collected fraction was stained with fluorescein-conjugated Ulex europaeus agglutinin I (UEA-I; Vector Laboratories) and examined using a BZ-X810 microscope. In separate analysis, the collected fraction was fixed with 4% paraformaldehyde (PFA) for 15 min at room temperature and permeabilized with 0.05% Triton X-100 in PBS for 15 min. The samples were blocked for 1 h at room temperature with 5% goat serum supplemented with an Fc receptor blocking buffer (Miltenyi Biotec, 130-059-901). For tumor cell detection, the samples were incubated overnight at 4°C with a ready-to-use monoclonal mouse anti-human cytokeratin AE1/AE3 antibody (Dako, IR053), followed by an Alexa Fluor 488-conjugated goat anti-mouse IgG (H+L) recombinant secondary antibody (Invitrogen, A28175; 1:500) for 2 h at room temperature. Subsequently, the samples were incubated with an Alexa Fluor 647-conjugated anti-human CD31 antibody (BioLegend, 303112; 1:200) for 90 min at room temperature. Nuclei were counterstained with DAPI (4′,6-diamidino-2-phenylindole; Dojindo). After washing, the samples were resuspended in a PermaFluor mounting medium, mounted on glass slides, and imaged using a BZ-X810 microscope. Circulating multicellular clusters were defined as aggregates comprising three or more cells.

### Isolation of TECs and NECs and cell culture

The human clear cell renal carcinoma cell line OS-RC-2 was obtained from the RIKEN Cell Bank (Tsukuba, Japan) and maintained in RPMI-1640 medium (Sigma-Aldrich) supplemented with 10% heat-inactivated fetal bovine serum (FBS). Human malignant melanoma A375 cells (LM-tumor) were purchased from the American Type Culture Collection (ATCC). A375SM (super-metastatic) melanoma cells (HM-tumor) were kindly provided by Dr. Fidler (M.D. Anderson Cancer Center, Houston, TX, USA). A375SM cells were established by in vivo selection of pulmonary metastatic lesions in nude mice, and such cells exhibited higher metastatic potential than parental A375 cells (37). These cells were cultured in Minimum Essential Medium (GIBCO) supplemented with 10% FBS and 1% penicillin/streptomycin antibiotic (Sigma-Aldrich). The MS1 pancreatic primary islet EC line was purchased from ATCC and cultured in DMEM (Sigma-Aldrich) supplemented with 10% FBS and 1% penicillin/streptomycin antibiotic. TECs and NECs were isolated as previously described (9,38). In brief, OS-RC-2, A375SM, or A375 tumors grown subcutaneously in nude mice (8–10-week-old BALB/c AJcl-nu/nu, CLEA Japan) were excised, minced, and enzymatically digested with collagenase II (Gibco, Thermo Fisher Scientific). Following red blood cell lysis (BD Biosciences), ECs were isolated via magnetic-activated cell sorting using anti-CD31 microbeads (Miltenyi Biotec) in accordance with the manufacturer’s protocol and then incubated with a mouse Fc receptor blocking reagent (Miltenyi Biotec). NECs were isolated from the dermal tissues of non-tumor-bearing mice using the same procedure. ECs were cultured in EGM-2 MV medium (Lonza) supplemented with 15% FBS. ECs were further purified by a second magnetic separation using FITC-conjugated *Bandeiraea simplicifolia* isolectin B4 (BSI-B4; Vector Laboratories). Cells were maintained at 37°C in a humidified incubator with 5% CO₂. The absence of *Mycoplasma pulmonis* contamination was confirmed by PCR.

### Plasmids and lentiviral transduction

For the generation of tdTomato-Luc2-expressing OS-RC-2 cells, a pCSII-CMV-tdTomato-Luc2 lentiviral vector was constructed using ptdTomato-C1 (Clontech, Palo Alto, CA, USA) and pGL4.50 [luc2/CMV/Hygro] (Promega, Madison, WI, USA), as previously described (39). For fluorescent labeling of ECs, TECs and NECs were transduced with the CS-CA-Venus lentiviral vector (RDB05965, RIKEN BioResource Research Center, Tsukuba, Japan). For the generation of Venus-RedLuc-expressing A375-SM cells, cDNA encoding red luciferase (RedLuc), which was kindly provided by Y. Ohmiya (AIST, Japan), was amplified by PCR and cloned into pCR-Blunt II-TOPO (Invitrogen). Subsequently, the RedLuc fragment was cloned into the XhoI and NotI sites of pCAGGS-Venus, and the resulting Venus-RedLuc fragment was subcloned into the EcoRI and NotI sites of CSII-CMV-MCS (RDB04377, RIKEN BioResource Research Center), as previously described (15). Lentiviral particles were produced by transfecting HEK293T cells with each lentiviral expression vector together with the packaging plasmids pCAG-HIVgp (RDB04394) and pCMV-VSV-G-RSV-Rev (RDB04393), which were obtained from the RIKEN BioResource Research Center, using the FuGENE HD Transfection Reagent (Promega) in accordance with the manufacturer’s instructions. Viral supernatants were collected and used to transduce the indicated tumor cells or ECs. Subsequently, fluorescent protein-positive populations were isolated by fluorescence-activated cell sorting (FACS) using a BD FACSAria II cell sorter (BD Biosciences).

### In vitro formation and characterization of tumor–EC clusters

To establish low-attachment culture conditions, flat- and round-bottom cell culture plates were coated with poly(2-hydroxyethyl methacrylate) (poly-HEMA; Sigma-Aldrich, P3932) as previously described, with slight modifications (40,41). Tumor cells (1 × 10³ cells) and ECs (1 × 10³ cells) were seeded in poly-HEMA-coated 96-well plates in EGM-2MV medium and cultured for 24 or 48 h, depending on the experiment. For cluster size analysis, the cells were co-cultured for 24 h, and the major and minor axes of individual clusters were measured from images acquired using a BZ-X810 microscope and BZ-X800 Analyzer software (Keyence, Osaka, Japan).

To visualize the spatial distribution of tumor cells and ECs within the clusters, tumor–EC clusters were generated using tdTomato-Luc2-expressing OS-RC-2 tumor cells and Venus-expressing TECs or NECs. After 24 h of co-culture, the clusters were embedded in iPGell (GenoStaff, Tokyo, Japan) and fixed with 4% PFA for 1 h. After blocking with 5% BSA for 1 h at room temperature, tumor cells were detected using a goat anti-Luc2 antibody (Novus Biologicals, NB100-1677; 1:1,000), followed by an Alexa Fluor 488-conjugated donkey anti-goat secondary antibody (Invitrogen; 1:400). ECs were detected using an anti-GFP antibody (MBL, 598; 1:500), followed by an Alexa Fluor 647-conjugated goat anti-rabbit secondary antibody (Invitrogen, A21244; 1:400). Fluorescence images were acquired using a BZ-X810 microscope.

### Mechanical stability and dissociation of tumor–EC clusters

After tumor cells and ECs were co-cultured under low-attachment conditions for 48 h, the resulting clusters were collected and washed with PBS. To assess mechanical stability, the clusters were subjected to 100 cycles of repeated pipetting. For dissociation assays, the clusters were incubated with 100 μL of 0.05 M EDTA (Dojindo) or 100 μL of collagenase II solution at 37°C for 15 min, followed by 10 cycles of pipetting. Following treatment, 900 μL of FBS was added to each sample, and cluster integrity was assessed by imaging using a BZ-X810 microscope.

### In vivo assessment of the metastatic and tumorigenic potential of tumor–EC clusters

Seven-week-old female BALB/c AJcl-nu/nu mice (CLEA Japan, Tokyo, Japan) were maintained under specific pathogen-free conditions. To evaluate the metastatic potential of tumor–EC clusters, tumor cells (1 × 10³ cells) and ECs (1 × 10³ cells) were seeded in poly-HEMA-coated 96-well plates in EGM-2MV medium and cultured for 24 h. The clusters generated from 96 wells were pooled, collected by centrifugation, resuspended in 100 μL of HBSS, and injected intravenously via the tail vein. Tumor burden was monitored by bioluminescence imaging using an IVIS Spectrum system (Caliper Life Sciences, Hopkinton, MA, USA) following the administration of VivoGlo™ Luciferin, In Vivo Grade (P1041; Promega) at the indicated time points.

To evaluate tumorigenic potential at limiting cell numbers, clusters were prepared under the same conditions. The clusters generated from 10 wells, corresponding to 1 × 10⁴ tumor cells, were pooled, resuspended in 100 μL of HBSS, and injected subcutaneously into mice. Tumor establishment was monitored by bioluminescence imaging using the IVIS Spectrum system at the indicated time points.

For histological analysis of experimental lung metastases, the lungs were collected at the indicated time points, embedded in an OCT compound, and frozen to prepare the frozen sections. After blocking with 5% BSA for 1 h at room temperature, tumor cells were detected using a goat anti-Luc2 antibody (Novus Biologicals, NB100-1677; 1:1,000), followed by an HRP-conjugated donkey anti-goat secondary antibody (Abcam, ab6885; 1:500) for 1 h at room temperature and visualized with DAB. ECs were detected using an anti-GFP antibody (MBL, 598; 1:500), followed by an AP-conjugated goat anti-rabbit IgG secondary antibody (Abcam, ab97048; 1:200) and visualized with Vulcan Red. Nuclei were counterstained with hematoxylin (Wako, 131-09665). Images were acquired using a NanoZoomer digital slide scanner (Hamamatsu Photonics, Hamamatsu, Japan).

### In vitro functional assays of tumor–EC clusters

To evaluate the adhesion of tumor–EC clusters to an endothelial monolayer, MS1 cells were seeded in 96-well plates and cultured for 24 h to form a monolayer. tdTomato-Luc2-expressing tumor cells (1 × 10² cells/well) and ECs (1 × 10² cells/well) were co-cultured in poly-HEMA-coated round-bottom 96-well plates for 24 h. Twenty clusters were collected, resuspended in 100 μL of EBM-2 supplemented with 5% FBS, and added to the MS1 monolayer. After incubation for 1 h, the wells were washed with PBS to remove nonadherent clusters and fixed with 4% PFA. Fluorescence images were acquired using a BZ-X810 microscope, and the number of adherent tumor clusters was counted. The adhesion of clusters generated in poly-HEMA-coated flat-bottom plates was evaluated separately using a HUVEC monolayer. tdTomato-Luc2-expressing tumor cells (1 × 10³ cells/well) and ECs (1 × 10³ cells/well) were co-cultured in poly-HEMA-coated flat-bottom 96-well plates for 24 h. The resulting clusters were added to the HUVEC monolayer and incubated for 30 min. After washing with PBS to remove nonadherent clusters, the luciferase activity of adherent tumor cells was measured after the addition of luciferin using a GloMax-Multi+ Detection System (Promega, Madison, WI, USA).

For the transendothelial migration assay, 24-well cell culture inserts with 8.0-μm pores (Greiner Bio-One) were coated with 100 μL of ready-to-use type IV collagen (Nitta Gelatin) for 30 min at room temperature. MS1 cells (1 × 10⁵ cells) were seeded onto the upper surface of the insert membrane and cultured for 4 h to form an endothelial monolayer. tdTomato-Luc2-expressing tumor cells (1 × 10² cells/well) and ECs (1 × 10² cells/well) were co-cultured in poly-HEMA-coated round-bottom 96-well plates for 24 h. Twenty clusters were collected, resuspended in 100 μL of DMEM containing 10% FBS, and added to the MS1 monolayer. After incubation for 10 h, the cells were fixed with 4% PFA and stained with DAPI. tdTomato-positive tumor cells that had migrated through the endothelial monolayer to the underside of the insert membrane were imaged using a BZ-X810 microscope (Keyence). For experiments using TGFB2-knockdown TECs, TECs were transfected with the respective siRNAs 24 h before the initiation of cluster formation. For experiments evaluating the effect of MMP2 knockdown, tumor–TEC clusters were initially formed for 24 h and then transfected with MMP2 siRNA without dissociation.

To assess tumor cell growth, tdTomato-Luc2-expressing tumor cells (1 × 10³ cells/well) and ECs (1 × 10³ cells/well) were co-cultured in EGM-2MV medium in poly-HEMA-coated round-bottom 96-well plates for the indicated time points. Tumor cell luciferase activity was measured after the addition of luciferin using the GloMax-Multi+ Detection System (Promega, Madison, WI, USA). To assess tumor cell survival under nutrient-restricted conditions, tdTomato-Luc2-expressing tumor cells (1 × 10³ cells/well) and ECs (1 × 10³ cells/well) were co-cultured in glucose-, glutamine-, and phenol red-free DMEM supplemented with 5% FBS in poly-HEMA-coated round-bottom 96-well plates for the indicated time points. Tumor cell luciferase activity was measured as previously described.

### Cluster dissociation and FACS

tdTomato-Luc2-expressing tumor cells (1 × 10³ cells/well) and Venus-expressing ECs (1 × 10³ cells/well) were co-cultured in poly-HEMA-coated flat-bottom 96-well plates for 48 h. The resulting clusters were incubated with 1 mL of collagenase II solution at 37°C for 30 min and subsequently dissociated by pipetting after the addition of 10 mL of DMEM containing 10% FBS. tdTomato-positive/Venus-negative tumor cells and Venus-positive/tdTomato-negative ECs were separately sorted using a BD FACSAria II cell sorter (BD Biosciences).

### Gene expression profiling and pathway analyses

Total RNA was extracted from FACS-sorted tumor cells and ECs using the ReliaPrep™ RNA Cell Miniprep System (Promega, Madison, WI, USA) in accordance with the manufacturer’s instructions. Microarray-based gene expression profiling was performed by Hokkaido System Science Co., Ltd. (Sapporo, Japan) using SurePrint G3 Human 8 × 60K Ver. 3.0 and SurePrint G3 Mouse Gene Expression 8 × 60K Microarray Ver. 2.0 (Agilent Technologies) for tumor cells and ECs, respectively. RNA concentration and purity were assessed using a NanoDrop 1000 spectrophotometer (Thermo Fisher Scientific), and RNA integrity was evaluated using an Agilent 2100 Bioanalyzer (Agilent Technologies). RNA labeling, hybridization, array scanning, and data processing were performed in accordance with the manufacturer’s protocols. The resulting gene expression data were used for subsequent analyses.

Ingenuity pathway analysis (IPA; QIAGEN) was performed using gene expression data from tumor cells. Separate analyses were performed for Tumor–TEC versus Tumor–NEC and Tumor–TEC versus Tumor-only comparisons. An expression fold-change cutoff of ≤−2.0 or ≥2.0 was applied for IPA. Canonical pathway analysis and Diseases and Bio Functions analysis were performed, and the predicted activation or inhibition was assessed using IPA activation *z*-scores. Comparison analysis and the molecule activity predictor were used to compare and visualize the predicted biological activities across the analyzed conditions.

### RNA isolation, reverse transcription, and quantitative real-time PCR

Total RNA was extracted using the ReliaPrep™ RNA Cell Miniprep System (Promega, Madison, WI, USA) in accordance with the manufacturer’s instructions. cDNA was synthesized using ReverTra-Plus (Toyobo, Osaka, Japan). Quantitative real-time PCR (qRT-PCR) was performed using the KAPA SYBR® FAST qPCR Kit (KAPA Biosystems, Boston, MA, USA) on a CFX real-time PCR system (Bio-Rad, Hercules, CA, USA). Relative mRNA expression levels were normalized to GAPDH/Gapdh or ACTB/Actb, as indicated, and calculated using the 2^−ΔΔCt^ method. The primer sequences used for qRT-PCR are listed in Supplementary Table 1.

### siRNA transfection

Stealth RNAi siRNAs targeting mouse TGFB2 and human MMP2, as well as a Stealth RNAi Negative Control Duplex, were obtained from Invitrogen (Thermo Fisher Scientific). siRNA transfection was performed using Lipofectamine RNAiMAX Transfection Reagent (Invitrogen) in accordance with the manufacturer’s instructions. The sequences of target-specific siRNAs are listed in Supplementary Table 2.

### Recombinant protein and inhibitor treatments

Tumor cells (1 × 10³ cells/well) were seeded in poly-HEMA-coated round-bottom 96-well plates and cultured for 48 h to form clusters. For gene expression analysis, tumor clusters were treated with recombinant mouse TGFβ2 (R&D Systems, 7346-B2) or recombinant mouse FGF1 (PeproTech, 45033A) at the indicated concentrations for 48 h before RNA extraction. To inhibit TGFβ signaling, the selective TGFβ receptor I (ALK5) inhibitor SB525334 (Selleck Chemicals) was added at the indicated concentration during tumor cell seeding, 24 h before treatment with recombinant TGFβ2.

For downstream signaling analysis, tumor clusters were treated with recombinant mouse TGFβ2 or recombinant mouse IL-6 (PeproTech, 200-06) at the indicated concentrations for 15 min. Then, the clusters were fixed with 4% PFA followed by cold methanol and blocked with 5% goat serum in PBS for 1 h. The samples were incubated overnight at 4°C with antibodies against phospho-SMAD2 (Ser465/467)/SMAD3 (Ser423/425; D27F4; Cell Signaling Technology, #8828) or phospho-STAT3 (Tyr705; D3A7; Cell Signaling Technology, #9145), as appropriate. Alexa Fluor 647-conjugated anti-rabbit IgG (Invitrogen, A21244) was used as the secondary antibody, followed by DAPI staining. Fluorescence images were acquired using a BZ-X810 microscope (Keyence).

### Statistical analysis

Statistical analyses of patient data were performed using JMP version 13 (SAS Institute, Tokyo, Japan). The differences in patient characteristics were analyzed using the chi-square test or Fisher’s exact test for categorical variables and Student’s *t*-test for continuous variables. Progression-free survival was estimated using the Kaplan–Meier method, and survival curves were compared using the log-rank test. Statistical analyses for experimental data were performed using GraphPad Prism (version 10; GraphPad Software). Data are presented as mean ± SD unless otherwise indicated. Comparisons between two independent groups were performed using an unpaired Student’s *t*-test or Welch’s *t*-test, as appropriate. Comparisons among three or more independent groups were performed using one-way ANOVA followed by Tukey’s or Dunnett’s multiple-comparisons test, as appropriate. When homogeneity of variance could not be assumed, Welch’s ANOVA followed by Dunnett’s T3 multiple-comparison test was used. Experiments involving two independent factors were analyzed using two-way ANOVA; repeated-measure analysis is performed when paired measurements were obtained from the same experimental units. Bioluminescence measurements obtained by in vivo imaging were log10-transformed before statistical analysis. All tests were two-sided, and *P* < 0.05 was considered statistically significant.

## Data Availability Statement

The microarray data generated in this study were deposited onto the Gene Expression Omnibus database. All other data supporting the findings of this study are available from the corresponding author upon reasonable request.

## Acknowledgments

We would like to thank Dr. I.J. Fidler for providing A375SM cells, the super-metastatic human malignant melanoma cell line. We also thank Ms. Y. Suzuki and Ms. T. Watanabe for their technical assistance with the experiments. The authors also thank Enago (www.enago.jp) for English-language editing. This work was supported by JSPS KAKENHI Grant Numbers 18K09715, 21K10107 and 24K02637 (to N. Maishi); the Japan Agency for Medical Research and Development (AMED) under Grant Number 22ama221209h0001 and 23ama221209h0002 (to N. Maishi); the Uehara Memorial Foundation, Shiseido Female Researcher Science Grant and the Asahi Glass Foundation (to N. Maishi); the Northern Advancement Center for Science & Technology (NOASTEC) and the Nakatani Foundation (to K. Hida).

## References

1. Gupta GP, Massagué J. Cancer metastasis: building a framework. Cell. Elsevier BV; 2006;127:679–95.

2. Dillekås H, Rogers MS, Straume O. Are 90% of deaths from cancer caused by metastases? Cancer Med. Wiley; 2019;8:5574–6.

3. Valastyan S, Weinberg RA. Tumor metastasis: molecular insights and evolving paradigms. Cell. Elsevier BV; 2011;147:275–92.

4. Joyce JA, Pollard JW. Microenvironmental regulation of metastasis. Nat Rev Cancer. Springer Science and Business Media LLC; 2009;9:239–52.

5. Fidler IJ, Balch CM. The biology of cancer metastasis and implications for therapy. Curr Probl Surg. Elsevier BV; 1987;24:129–209.

6. Folkman J. Tumor angiogenesis: therapeutic implications. N Engl J Med. Massachusetts Medical Society; 1971;285:1182–6.

7. Folkman J. Role of angiogenesis in tumor growth and metastasis. Semin Oncol. Elsevier BV; 2002;29:15–8.

8. Matsuda K, Ohga N, Hida Y, Muraki C, Tsuchiya K, Kurosu T, et al. Isolated tumor endothelial cells maintain specific character during long-term culture. Biochem Biophys Res Commun. Elsevier BV; 2010;394:947–54.

9. Hida K, Hida Y, Amin DN, Flint AF, Panigrahy D, Morton CC, et al. Tumor-associated endothelial cells with cytogenetic abnormalities. Cancer Res. American Association for Cancer Research (AACR); 2004;64:8249–55.

10. Akino T, Hida K, Hida Y, Tsuchiya K, Freedman D, Muraki C, et al. Cytogenetic abnormalities of tumor-associated endothelial cells in human malignant tumors. Am J Pathol. Elsevier BV; 2009;175:2657–67.

11. Akiyama K, Ohga N, Hida Y, Kawamoto T, Sadamoto Y, Ishikawa S, et al. Tumor endothelial cells acquire drug resistance by MDR1 up-regulation via VEGF signaling in tumor microenvironment. Am J Pathol. Elsevier BV; 2012;180:1283–93.

12. Kikuchi H, Maishi N, Annan DA, Alam MT, Dawood RIH, Sato M, et al. Chemotherapy-induced IL8 upregulates MDR1/ABCB1 in tumor blood vessels and results in unfavorable outcome. Cancer Res. American Association for Cancer Research (AACR); 2020;80:2996–3008.

13. Ohga N, Ishikawa S, Maishi N, Akiyama K, Hida Y, Kawamoto T, et al. Heterogeneity of tumor endothelial cells: comparison between tumor endothelial cells isolated from high- and low-metastatic tumors. Am J Pathol. Elsevier BV; 2012;180:1294–307.

14. Yamamoto K, Ohga N, Hida Y, Maishi N, Kawamoto T, Kitayama K, et al. Biglycan is a specific marker and an autocrine angiogenic factor of tumour endothelial cells. Br J Cancer. Springer Science and Business Media LLC; 2012;106:1214–23.

15. Maishi N, Ohba Y, Akiyama K, Ohga N, Hamada J-I, Nagao-Kitamoto H, et al. Tumour endothelial cells in high metastatic tumours promote metastasis via epigenetic dysregulation of biglycan. Sci Rep. Springer Science and Business Media LLC; 2016;6:28039.

16. Aceto N, Bardia A, Miyamoto DT, Donaldson MC, Wittner BS, Spencer JA, et al. Circulating tumor cell clusters are oligoclonal precursors of breast cancer metastasis. Cell. 2014;158:1110–22.

17. Aceto N. Bring along your friends: Homotypic and heterotypic circulating tumor cell clustering to accelerate metastasis. Biomed J. Elsevier BV; 2020;43:18–23.

18. Szczerba BM, Castro-Giner F, Vetter M, Krol I, Gkountela S, Landin J, et al. Neutrophils escort circulating tumour cells to enable cell cycle progression. Nature. 2019;566:553–7.

19. Sugino T, Yamaguchi T, Ogura G, Saito A, Hashimoto T, Hoshi N, et al. Morphological evidence for an invasion-independent metastasis pathway exists in multiple human cancers. BMC Med. Springer Science and Business Media LLC; 2004;2:9.

20. Sugino T, Yamaguchi T, Ogura G, Kusakabe T, Goodison S, Homma Y, et al. The secretory leukocyte protease inhibitor (SLPI) suppresses cancer cell invasion but promotes blood-borne metastasis via an invasion-independent pathway. J Pathol. Wiley; 2007;212:152–60.

21. Kats-Ugurlu G, Roodink I, de Weijert M, Tiemessen D, Maass C, Verrijp K, et al. Circulating tumour tissue fragments in patients with pulmonary metastasis of clear cell renal cell carcinoma. J Pathol. Wiley; 2009;219:287–93.

22. Yadav A, Kumar B, Yu J-G, Old M, Teknos TN, Kumar P. Tumor-Associated Endothelial Cells Promote Tumor Metastasis by Chaperoning Circulating Tumor Cells and Protecting Them from Anoikis. PLoS One. 2015;10:e0141602.

23. Sharma U, Medina-Saenz K, Miller PC, Troness B, Spartz A, Sandoval-Leon A, et al. Heterotypic clustering of circulating tumor cells and circulating cancer-associated fibroblasts facilitates breast cancer metastasis. Breast Cancer Res Treat. Springer Science and Business Media LLC; 2021;189:63–80.

24. Butler JM, Kobayashi H, Rafii S. Instructive role of the vascular niche in promoting tumour growth and tissue repair by angiocrine factors. Nat Rev Cancer. Springer Science and Business Media LLC; 2010;10:138–46.

25. Oria VO, Castro JL, de Pina Roque J, Martinez AG, Jørgensen FI, Lukassen MV, et al. Crosstalk between tumor endothelial cells and cancer cells is important for metastasis initiation. Cell Commun Signal. Springer Science and Business Media LLC; 2025;23:443.

26. Walther MM, Kleiner DE, Lubensky IA, Pozzatti R, Nyguen T, Gnarra JR, et al. Progelatinase A mRNA expression in cell lines derived from tumors in patients with metastatic renal cell carcinoma correlates inversely with survival. Urology. Elsevier BV; 1997;50:295–301.

27. Takahashi M, Oka N, Naroda T, Nishitani M-A, Kanda K, Kanayama H-O, et al. Prognostic significance of matrix metalloproteinases-2 activation ratio in renal cell carcinoma. Int J Urol. Wiley; 2002;9:531–8.

28. Neiva KG, Warner KA, Campos MS, Zhang Z, Moren J, Danciu TE, et al. Endothelial cell-derived interleukin-6 regulates tumor growth. BMC Cancer. Springer Science and Business Media LLC; 2014;14:99.

29. Kim HS, Chen Y-C, Nör F, Warner KA, Andrews A, Wagner VP, et al. Endothelial-derived interleukin-6 induces cancer stem cell motility by generating a chemotactic gradient towards blood vessels. Oncotarget. Impact Journals, LLC; 2017;8:100339–52.

30. Kamińska K, Czarnecka AM, Escudier B, Lian F, Szczylik C. Interleukin-6 as an emerging regulator of renal cell cancer. Urol Oncol. Elsevier BV; 2015;33:476–85.

31. Fridrichova I, Kalinkova L, Ciernikova S. Clinical relevancy of circulating tumor cells in breast cancer: Epithelial or mesenchymal characteristics, single cells or clusters? Int J Mol Sci. MDPI AG; 2022;23:12141.

32. Wu S, Rong S, He A, Xia Y, Xu F. Isolation and typing techniques for circulating tumor cells. Biomark Res. Springer Science and Business Media LLC; 2026;14:22.

33. Sarioglu AF, Aceto N, Kojic N, Donaldson MC, Zeinali M, Hamza B, et al. A microfluidic device for label-free, physical capture of circulating tumor cell clusters. Nat Methods. Springer Science and Business Media LLC; 2015;12:685–91.

34. Deng T, Wu H, Brittain ST, Whitesides GM. Prototyping of masks, masters, and stamps/molds for soft lithography using an office printer and photographic reduction. Anal Chem. American Chemical Society (ACS); 2000;72:3176–80.

35. Mutlu BR, Smith KC, Edd JF, Nadar P, Dlamini M, Kapur R, et al. Non-equilibrium inertial separation array for high-throughput, large-volume blood fractionation. Sci Rep. Springer Science and Business Media LLC; 2017;7:9915.

36. Edd JF, Mishra A, Dubash TD, Herrera S, Mohammad R, Williams EK, et al. Microfluidic concentration and separation of circulating tumor cell clusters from large blood volumes. Lab Chip. Royal Society of Chemistry (RSC); 2020;20:558–67.

37. Kozlowski JM, Hart IR, Fidler IJ, Hanna N. A human melanoma line heterogeneous with respect to metastatic capacity in athymic nude mice. J Natl Cancer Inst. 1984;72:913–7.

38. Maishi N, Sakurai Y, Hatakeyama H, Umeyama Y, Nakamura T, Endo R, et al. Novel antiangiogenic therapy targeting biglycan using tumor endothelial cell-specific liposomal siRNA delivery system. Cancer Sci. Wiley; 2022;113:1855–67.

39. Morimoto M, Maishi N, Tsumita T, Alam MT, Kikuchi H, Hida Y, et al. miR-1246 in tumor extracellular vesicles promotes metastasis via increased tumor cell adhesion and endothelial cell barrier destruction. Front Oncol. 2023;13:973871.

40. Folkman J, Moscona A. Role of cell shape in growth control. Nature. Springer Science and Business Media LLC; 1978;273:345–9.

41. Kuroda Y, Wakao S, Kitada M, Murakami T, Nojima M, Dezawa M. Isolation, culture and evaluation of multilineage-differentiating stress-enduring (Muse) cells. Nat Protoc. Springer Science and Business Media LLC; 2013;8:1391–415.

