## Supplementary Figures and Tables for "Tumor endothelial cells promote metastasis as functional components of heterotypic tumor clusters"

### Supplementary Figure 1

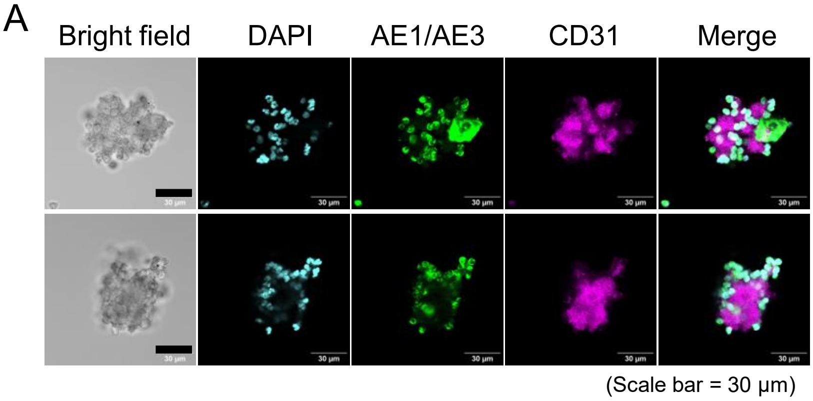


**Supplementary Figure 1.** (A) Representative immunofluorescence images showing CD31-positive cells associated with AE1/AE3-positive tumor cell clusters isolated from the peripheral blood of patients with RCC. Scale bars, 30 μm.

### Supplementary Figure 2

A

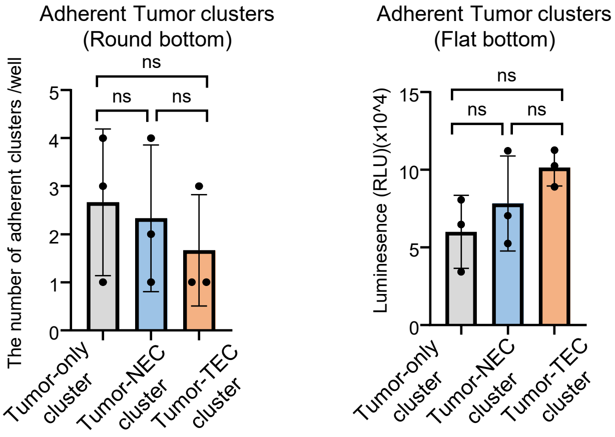


**Supplementary Figure 2.** (A) Adhesion of Tumor-only, Tumor–NEC, and Tumor–TEC clusters on an endothelial monolayer. Data are presented as mean ± SD ($n = 3$). Statistical analysis was performed using one-way ANOVA followed by Tukey’s multiple-comparison test. ns, not significant.

### Supplementary Figure 3

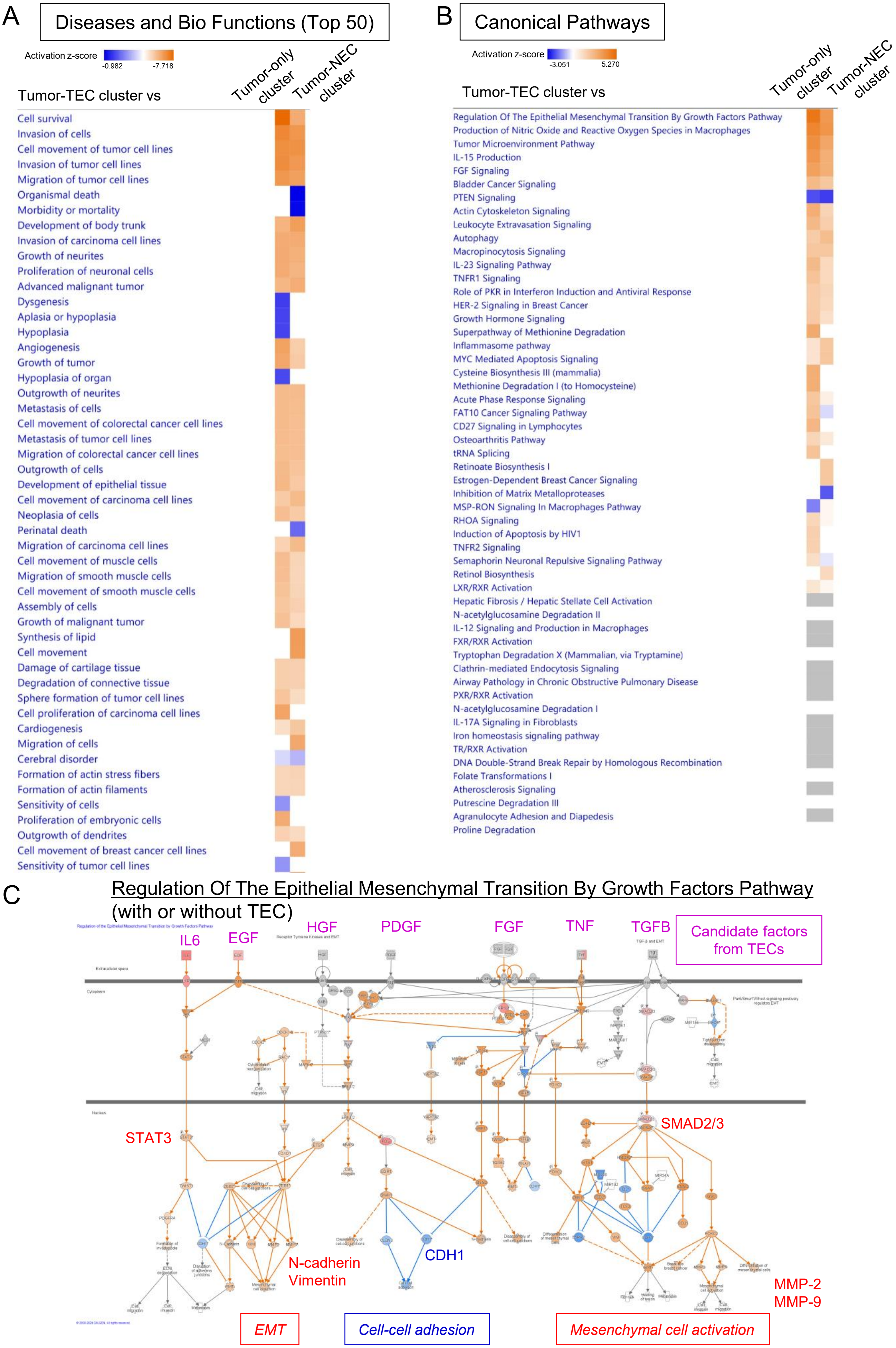

**Supplementary Figure 3. IPA of tumor cells isolated from Tumor–TEC clusters.** (A) Heatmap showing the top 50 Diseases and Bio Functions identified by IPA in tumor cells isolated from Tumor–TEC clusters compared with Tumor-only and Tumor–NEC clusters. The colors indicate the IPA activation $z$-scores, with orange and blue representing the predicted activation and inhibition, respectively. (B) Heatmap showing all canonical pathways identified by IPA in tumor cells isolated from tumor–TEC clusters compared with Tumor-only and Tumor–NEC clusters. The colors indicate the IPA activation $z$-scores, with orange and blue representing the predicted activation and inhibition, respectively. (C) Detailed IPA pathway map of “Regulation of the Epithelial Mesenchymal Transition by Growth Factors.” The node and edge colors indicate the predicted biological activity states based on the IPA $z$-score algorithm rather than individual gene expression levels. Orange indicates the predicted activation; blue indicates the predicted inhibition, and gray indicates that the activity state could not be predicted.

### Supplementary Figure 4

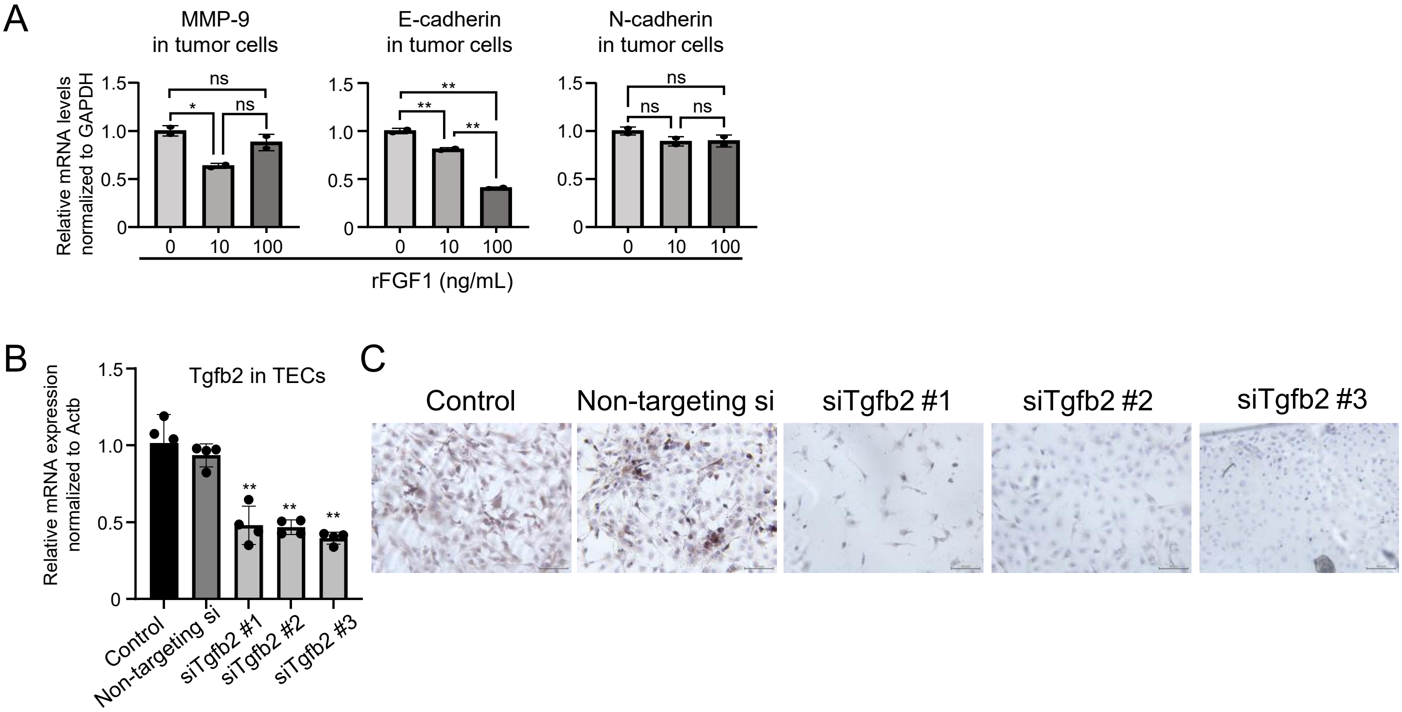


**Supplementary Figure 4. Additional analyses supporting TEC-derived angiocrine signaling in Tumor–TEC clusters.** (A) Expression of EMT-related genes was evaluated by qRT-PCR in Tumor-only clusters following treatment with recombinant FGF1 at the indicated concentrations. Data are presented as mean ± SD ($n = 3$). Statistical analyses were performed separately for each gene using one-way ANOVA followed by Tukey’s multiple-comparison test. $*P < 0.05$; $**P < 0.01$; ns, not significant. (B) TGFβ2 mRNA expression in TECs transfected with nontargeting siRNA or three independent siRNAs targeting TGFβ2 was evaluated by qRT-PCR. Data are presented as mean ± SD ($n = 3$). Statistical analysis was performed using one-way ANOVA followed by Dunnett’s multiple-comparison test, with nontargeting siRNA as the control. $**P < 0.01$. (C) Representative immunocytochemical images showing TGFβ2 expression in TECs following TGFB2 knockdown. TGFβ2 was detected by DAB staining with hematoxylin counterstaining.

### Supplementary Figure 5

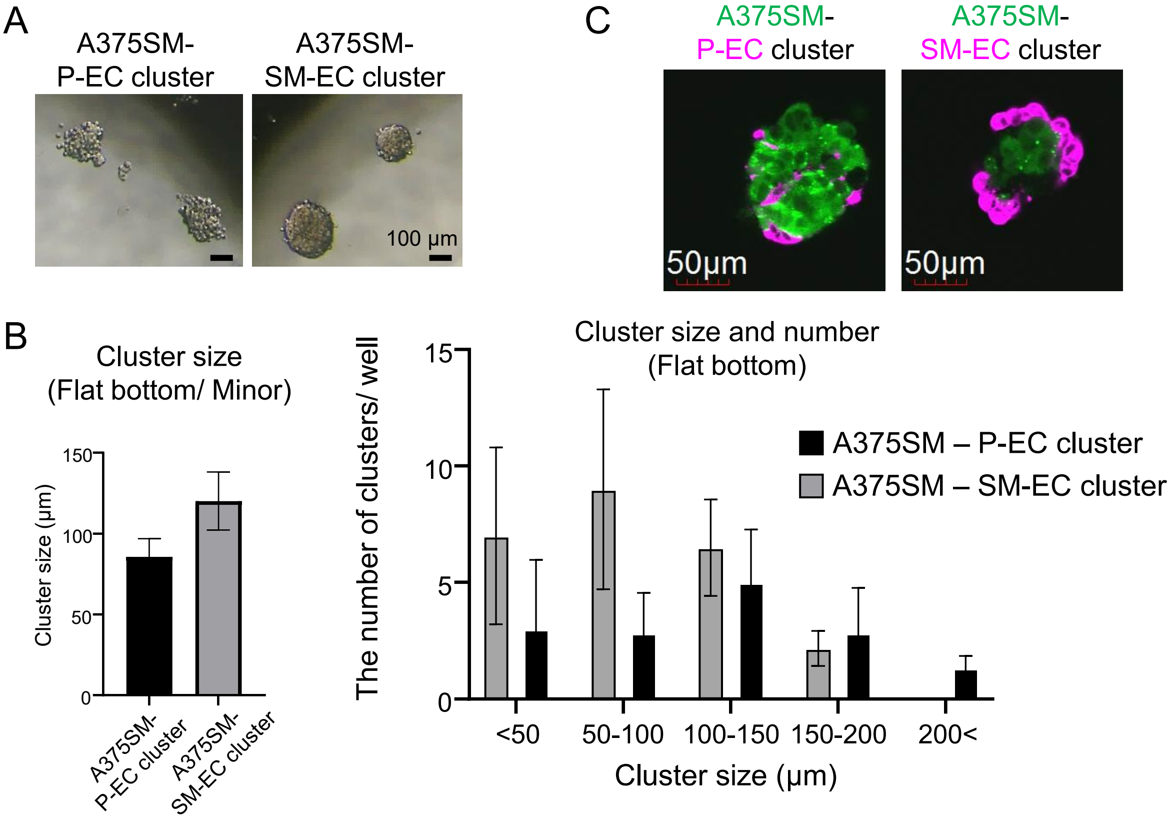



**Supplementary Figure 5. Formation and characterization of melanoma cell (A375SM)–EC clusters.** (A) Representative bright-field images of clusters formed by co-culturing A375SM melanoma cells with tumor endothelial cells isolated from low metastatic (P-ECs) or highly metastatic (SM-ECs) melanoma tumors in poly-HEMA-coated plates. Scale bar, 100 μm. (B) Cluster size was quantified by measuring the minor axis of individual clusters (left), and cluster size distribution and number were evaluated (right). Data are presented as mean ± SD (six wells per group). (C) Representative fluorescence images showing the spatial distribution of A375SM melanoma cells (green) and P-ECs or SM-ECs (magenta) within clusters. Scale bars, 50 μm.

Supplementary Table 1. Primer sequences used for quantitative real-time PCR

| Species | Gene | Forward primer (5'–3') | Reverse primer (5'–3') |
| --- | --- | --- | --- |
| Human | *ACTB* | TTACAGGAAGTCCCTTGCCATCC | AAGCAATGCTATCACCTCCCCTG |
| Human | *GAPDH* | ACAGTCAGCCGCATCTTCTT | GCCCAATACGACCAAATCC |
| Human | *MMP2* | AGCGAGTGGATGCCGCCTTTAA | CATTCCAGGCATCTGCGATGAG |
| Human | *MMP9* | ATGGTCCTCGCCCTGAA | GCACAGTAGTGGCCGTAGAAG |
| Human | *CDH2* | TGGGTCTGTTTTATTACTCCTGGTG | AGCGAGCTGATGACAAATAGCG |
| Human | *CDH1* | GGCTTCCCTCTTTCATCTCC | CTTTTCATAGTTCCGCTCTGTCTT |
| Human | *VIM* | CCCTCACCTGTGAAGTGGAT | GCTTCAACGGCAAAGTTCTC |
| Mouse | *Gapdh* | TCTGACGTGCCGCCTGGAG | TCGCAGGAGACAACCTGGTC |
| Mouse | *Actb* | TTTGCACATGCCGGAGCCGTTG | TTTGCAGCTCCTTCGTTGCCGG |
| Mouse | *Tgfb2* | TGGCTTCACCACAAAGACAG | CCTCGAGCTCTTCGCTTTTA |
| Mouse | *Fgf1* | TGACCATTGGCTGCGCTAAC | GGCCAGCCAGTTGTCCTCTT |
| Mouse | *Il6* | AGCTGGAGTCACAGAAGGAGTGGC | GGCATAACGCACTAGGTTTGCCGAG |

Supplementary Table 2. siRNA sequences used in this study

| Species | Gene | Stealth siRNA ID | Sense (5'–3') | Antisense (5'–3') |
| --- | --- | --- | --- | --- |
| Mouse | *Tgfb2* | MSS211652 | GGAUUGAACUGUAUCAGAUCCUUAA | UUAAGGAUCUGAUACAGUUCAAUCC |
| Mouse | *Tgfb2* | MSS211653 | GAGUUCAGGGUCUUCCGCUUGCAAA | UUUGCAAGCGGAAGACCCUGAACUC |
| Mouse | *Tgfb2* | MSS211654 | GCUGUACCUUCGUGCCGUCUAAUAA | UUAUUAGACGGCACGAAGGUACAGC |
| Human | *MMP2* | HSS106612 | GCAGGGAAUGAAUACUGGAUCUACU | AGUAGAUCCAGUAUUCAUUCCCUGC |
| Human | *MMP2* | HSS106613 | CCAGAUGUGGCCAACUACAACUUCU | AGAAGUUGUAGUUGGCCACAUCUGG |
| Human | *MMP2* | HSS106614 | CCCUUCUUGUUCAAUGGCAAGGAGU | ACUCCUUGCCAUUGAACAAGAAGGG |
